# The essential detail: complete haplotype sequences of five human immune regions resolve structure, phase and allelic variation

**DOI:** 10.64898/2026.12.21.775791

**Authors:** Chul-Woo Pyo, Daniel E. Geraghty

## Abstract

**Background:** Immune-response genes lie in the genome’s most polymorphic and complex regions, yet genotyping methods centered on these systems omit detail that may be functionally important.

**Results:** From whole-genome PacBio HiFi reads alone, with no parental, Hi-C or ultralong data, we assembled both haplotypes of five regions — MHC, LRC, FCGR, IGHC and TCRB — in one cohort of 69 individuals. In the MHC, phase separated into two regimes set by the sequence, not the method: reads phase heterozygous sequence directly, while across identical stretches longer than a read a population panel was required, cutting switch errors in held-out samples from 82 to 22. Each block is reported as read- or panel-phased with its confidence; the other four regions have no such panel, and there duplicated sequence defeated the approach. FCGR and IGHC gave both sides of the Fc gamma receptor–IgG interaction in the same people, which varied independently.

**Conclusions:** One dataset per person supplies gene content, alleles, structure and phase across all five regions, and this study alone contributes 88 novel complete MHC sequences in addition to phased sequences from other targeted immune gene regions. The approach extends to sequencing the extended MHC in cases and ancestry-matched controls carrying the same classical HLA risk haplotypes, where a discovery set could identify candidate differences, including structural and noncoding variants, for testing in larger cohorts. Linkage disequilibrium would no longer hide what differs within a risk haplotype, even where it still prevents singling out the variant that acts.

## Background

The genes that determine how a person responds immunologically are concentrated in individual clustered, highly polymorphic regions, most of them long-standing targets of disease association studies. The MHC on chromosome 6 carries the HLA genes together with more than 200 additional loci; of those predicted to be expressed, about 40% have a recognized immune function [1,2]. The leukocyte receptor complex on chromosome 19 carries the KIR and LILR genes, which supply the receptor side of MHC class I recognition and whose haplotypes differ from one another in gene content as well as in allele sequence [3]. A further receptor–ligand pair is encoded by the Fc gamma receptor cluster on chromosome 1q23.3 and the immunoglobulin heavy-chain constant region on chromosome 14q32.33, whose products together set the strength of IgG-mediated effector function [4]. Each of these regions adds copy-number variation, segmental duplication and paralogs that differ at only a handful of positions [5–7]. Variation across them bears on transplantation [8], autoimmunity and infection [9], cancer immunotherapy [10] and the response to therapeutic antibodies [11].

How that variation is measured has itself been the focus of sustained technical effort, each advance capturing more of the detail these gene systems hold. The longest-standing of those efforts has been driven by clinical HLA typing in support of hematopoietic and solid organ transplantation, where next-generation sequencing now resolves mismatches that earlier methods could not distinguish, yet still returns the result as an allele name derived from selected exons [8]. Genotyping of the KIR region has more recently advanced to resolve allele content at all 17 loci alongside copy number and centromeric and telomeric haplotype structure, although short-read data leave exact haplotype pairs ambiguous in most individuals [12,13]. HLA class I allotypes carrying the C1, C2 and Bw4 epitopes are the ligands for these receptors, and pairing allele-level KIR calls with HLA typing in the same people exposes inherited receptor–ligand configurations that gene-content typing conceals [12]. Other gene systems have been used extensively in disease association studies while the methods available to genotype them have lagged behind. FCGR copy number is measured by a dedicated assay built for that purpose [14], and allelic variation is in most studies reduced to two common amino acid positions; for the ligand, IGHG has been harder still to read at the sequence level and has been characterized largely by serology [15]. Where both have been typed together, as in a recent study of 1,214 participants from two type 1 diabetes prevention trials, the variants assayed were a preselected functional panel and phase between the constant-region exons was recovered by lookup against population long-read data rather than observed [16]. In each case phase between genes is inferred from population frequencies, non-coding sequence goes unread, and any structural arrangement the assay was not designed for is invisible. Association studies then stratify people on a single variant, most often FCGR3A F158V or one HLA allele, and treat each stratum as homogeneous [10,11,17], even though receptor affinity for IgG depends on which variant a person carries and IgG3 allotypes differ among themselves in that binding [4,18], while an HLA allele name leaves the surrounding MHC unspecified, where coding variation outside the classical loci is extreme [19].

Efforts to describe MHC variation as a whole began with complete sequences assembled from BAC clones of homozygous cell lines [1,2]. Building on that work, later studies produced near-complete MHC references from HLA-homozygous cell lines by hybrid capture of short reads [19] and from trios [20]. These approaches were limited by scalability, by inherent error, and by the inability to phase data from heterozygous individuals. Assessment of heterozygous individuals followed, combining several data types [21–23], using targeted capture [24], or pairing nanopore adaptive sampling with reference-panel phasing [25]. Advances in generating HiFi sequence have since supported whole-genome, population-scale resources. A first draft human pangenome assembled 47 phased diploid genomes from a genetically diverse cohort, each covering more than 99% of the expected sequence [26]. One consortium sequenced 65 diverse human genomes into 130 haplotype-resolved assemblies, among them contiguous MHC sequences, closing 92% of previous assembly gaps and reaching telomere-to-telomere status for 39% of chromosomes [27]; a parallel release now holds 460 haplotypes, selected to cover common variation, and reports thousands of telomere-to-telomere chromosomes [28]. Population-specific resources have followed, among them 116 haplotype-phased assemblies representing 36 minority Chinese ethnic groups [29] and assemblies from 53 individuals of diverse Arab ethnicities at an average N50 of 124 Mb [30]. All of these remain dependent on trio data and on Hi-C or ultralong reads for unambiguous phase; the Arab reference, for instance, reports 35-fold HiFi coverage alongside 54-fold ultralong and 65-fold Hi-C. Scale has been reached by another route: 1,019 of the same 1000 Genomes samples were sequenced with nanopore reads at a median 16.9-fold coverage and genotyped against a pangenome graph, uncovering more than 100,000 sequence-resolved biallelic structural variants, but that approach returns genotypes rather than assembled haplotypes [31]. Data assembly and analysis, although far advanced over earlier applications, remains a substantial undertaking in these studies.

In this study we take initial steps toward routine genotyping of immune response gene regions from a modest experimental effort at a cost directed toward scalability. We have developed analysis tools that assemble phased haplotypes from diploid individuals across the complete MHC, LRC, FCGR, IGHC and TCRB regions from ordinary HiFi datasets, with no parental, Hi-C or ultralong data. We report assembly and phasing metrics for each region and show that one dataset can deliver phased haplotypes across several immune regions at once in 69 individuals, with 24 same-sample reference assemblies and two complete trios as benchmarks. The resulting assemblies can be interrogated with generally available analysis and AI tools to extract the genetic detail most relevant to function and, through application, to disease. This work establishes three points. HiFi reads alone phase a heterozygous MHC over most of its length, and positions at which a population panel must take over are defined. The resultant assembled MHC sequence carries a vast array of detail and structure that high resolution HLA allele names evidently do not record alone. The assembly approach extends to the four regions, and in particular to FCGR and IGHC, which encode the receptor and the ligand of a single interaction, revealing where a study that stratifies on one variant discards most of the variation these haplotypes carry. Together these three points bear on disease genetics, not on method alone. Where a disease association maps into one of these regions, as associations persistently do, the complete phased haplotypes of a modest number of cases and controls can now be read from ordinary HiFi data, so that which sequence on which haplotype differs between them becomes a measurement rather than an inference from linkage.

## Results

Immunogenetic studies almost always reduce a region to one marker: an HLA allele name, a KIR gene-content motif, an *FCGR3A* genotype, an IgG allotype. The assembled haplotypes replace that reduction with a direct measurement of how much of the rest of a region two people with the same marker value have in common. That measurement depends on haplotypes that are complete, accurate and correctly phased, criteria which motivated this study.

### Assembly of five immune regions from HiFi reads alone

The cohort chosen for study comprised 69 individuals drawn from 23 populations in five continental groups, 47 of them from the 1000 Genomes PacBio set and 22 sequenced by HPRC (Table 1; Fig. 1A). Whole-genome HiFi coverage was a median 40×, ranging from 31× to 119× across individuals, and the median read N50 was 18.5 kb (Fig. 1B). Three sources of truth were available to judge the assemblies against. Twenty-four individuals have a published assembly of the same cell line, although for 22 of them that assembly was built from the same HiFi reads used here, so those comparisons are not independent of our input (see Limits). Twenty-five have published HLA and KIR typing, and two are the children of complete trios, whose parental assemblies allow parent-of-origin phase to be checked directly. Counting one further individual whose published assembly comes from HGSVC3 rather than HPRC, 25 of the 69 can be compared against an assembly of the same cell line, and the 88 MHC haplotypes carried by the other 44 are unique to this study.

**Fig. 1.**
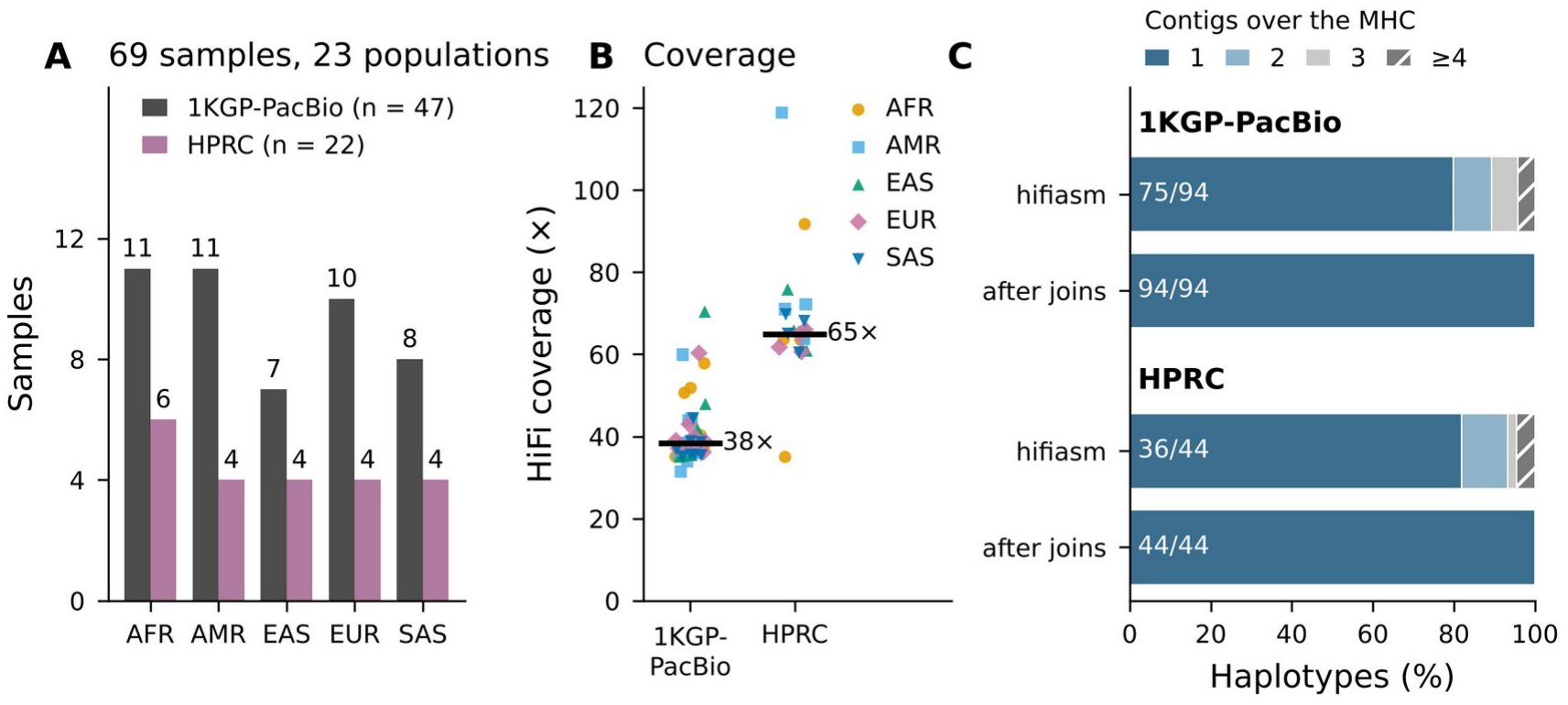
Cohort and MHC contiguity. **A** Samples per continental superpopulation in the 1KGP-PacBio (*n* = 47) and HPRC (*n* = 22) sets. **B** Whole-genome HiFi coverage per sample; the bar is the median (38× and 65×). **C** Contigs per MHC haplotype, from hifiasm and after read-supported joins. Single-contig haplotypes rose from 75/94 to 94/94 (1KGP-PacBio) and 36/44 to 44/44 (HPRC).

**Table 1.**
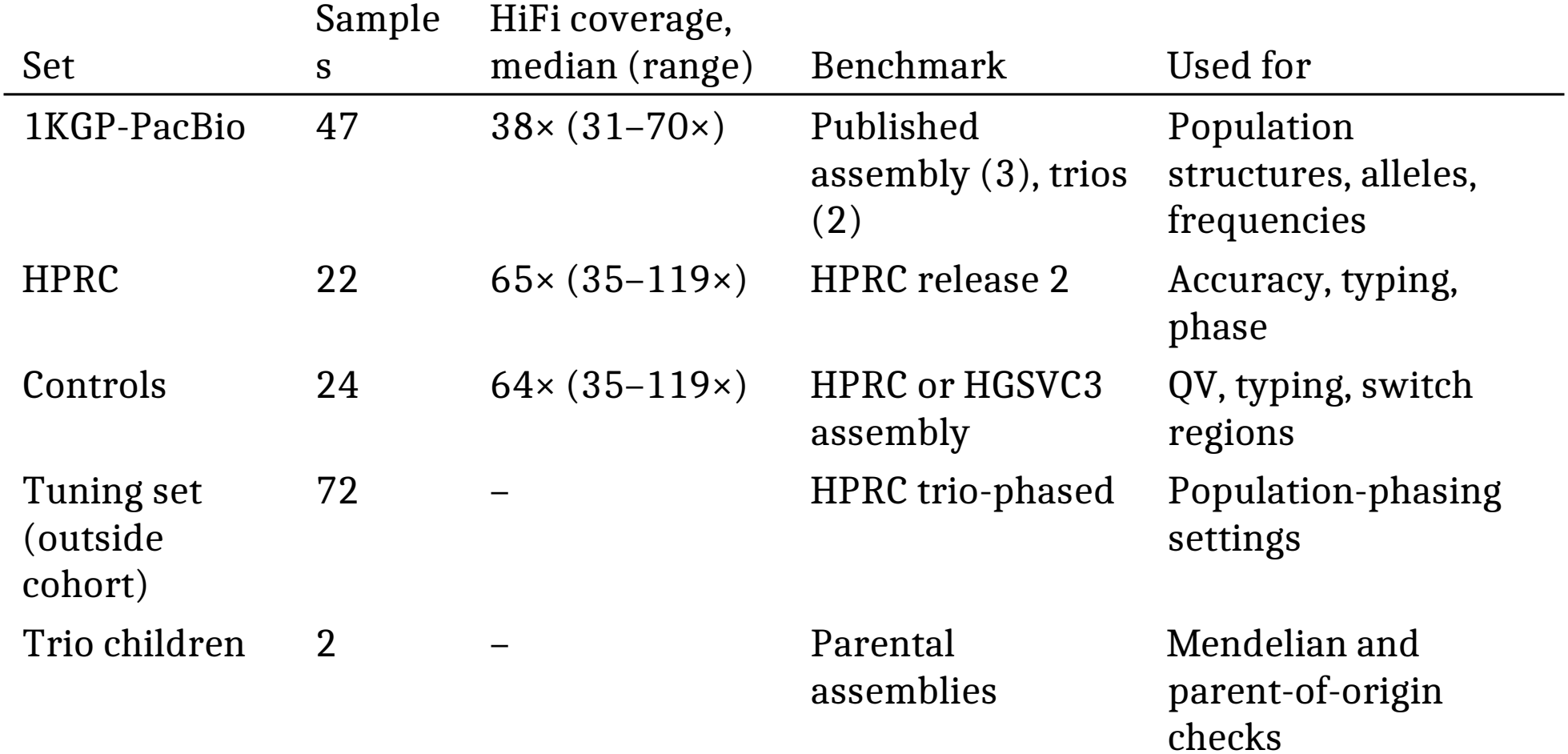
Cohort and benchmark sets.

Each read set was interrogated with capture probes spanning the five regions under a single workflow, identical across all 69 individuals and all five regions, assembled per region with hifiasm [32] and joined into haplotypes by rules that draw only on the reads and on local reassembly across each junction. No reference sequence and no panel haplotype enters an assembled haplotype, so the assemblies are independent of the benchmarks below and of the panel used later.

### Contiguity

The 69 individuals yield 138 haplotypes per region. The MHC and TCRB were each recovered as a single contig spanning the full region on all 138 haplotypes. FCGR reached a single contig on 137 of 138; the remaining haplotype was broken outside the gene cluster, so that all 138 spanned *FCGR2A* through *FCGR2B* — the interval carrying every functional variant analysed here — without a gap (Additional file 2: Table S5; Fig. 1C).

The LRC was scored differently for a structural reason: two repeats of 133 kb and 408 kb exceed any HiFi read, so contiguity across them is unattainable in principle. Scored as three blocks delimited by those repeats, each was recovered as one piece on 134, 132 and 138 of 138 haplotypes.

In IGHC the shortfall is biological. A complete germline structure was recovered on 94 of 138 haplotypes, and 39 of the 44 incomplete haplotypes derive from class-switched clones of the B-lymphoblastoid cell lines, where class switch recombination has physically deleted part of the locus: the sequence is absent from the template, not from the assembly. These haplotypes were identified as incomplete and excluded from the germline set rather than counted within it since the cultured cell lines no longer carried the germline configuration.

### Base accuracy

The 24 individuals with a published assembly of the same cell line give a median base accuracy of QV 52.4, about one error per 174 kb. Accuracy differs markedly by region: the MHC stands at QV 54.4, one error per 275 kb, with TCRB higher still at 57.3 (one per 537 kb) and the LRC at 50.4 (one per 110 kb), while FCGR at 46.1 and IGHC at 46.0 fall furthest, at roughly one error per 40 kb. The gradient tracks duplication content, with the two most duplicated regions scoring lowest.

Two things pull these figures in opposite directions. Every value is a lower bound, because where our haplotype and the published assembly disagree the difference is counted against ours, whichever of the two is actually wrong. Pulling the other way, for 22 of the 24 the published assembly was built from the same HiFi reads we used, so an error in those reads appears in both and goes undetected. The two controls sequenced independently bear this out: HG01258 and HG01530 gave a median QV of 52.1 in the MHC against 54.5 for the other controls, and 45.4 in the LRC against 50.9.

### Reads phase locally; a population panel is required across identical stretches

Phase in the MHC was determined by whether the two haplotypes differ within the span of a read. Where they do, the reads carry phase and no inference is needed; within the HLA C–B, DR–DQ and DP units there was one switch across all controls as assembled and none after phasing. Where they are identical for longer than a read, no read overlaps a heterozygous site on both sides, so read-based phasing cannot bridge the gap even in principle. Every sample carried at least one such stretch within class I (Additional file 1: Fig. S1).

### Population phasing across identical stretches

Each junction was scored against a panel of 584 complete MHC haplotypes from HPRC release 2 and HGSVC3, first locally over the flanking sequence and then by a whole-region Li–Stephens mosaic model [39]. The stages contribute separately: segment switch errors against truth fell from 320 as assembled to 173 after local scoring and 143 after the mosaic model in the 72 tuning samples (55%), and from 82 to 36 to 22 in the 25 held-out test samples (73%, with no tuning on those individuals; Fig. 3A).

On the 24 benchmark individuals, switch regions fell from 58 to 17. The seventeen are not of one kind: five were phase errors within heterozygous sequence and twelve lay across identical stretches, where the panel was asked to decide and decided wrongly (Fig. 2A,B). Fourteen of the 24 had no switch anywhere in the MHC, 19 of 24 no phase error inside a contig, and median switch-free NG50 reached the full 4.97 Mb, so for more than half the controls the region is a single correctly phased block (Fig. 2C). At the three junctions between HLA units, switches fell from 9 to 0 of 18 informative controls at A | C–B, from 7 to 1 of 23 at C–B | DR–DQ, and from 2 to 0 of 23 at DR–DQ | DP (Fig. 3B).

**Fig. 2.**
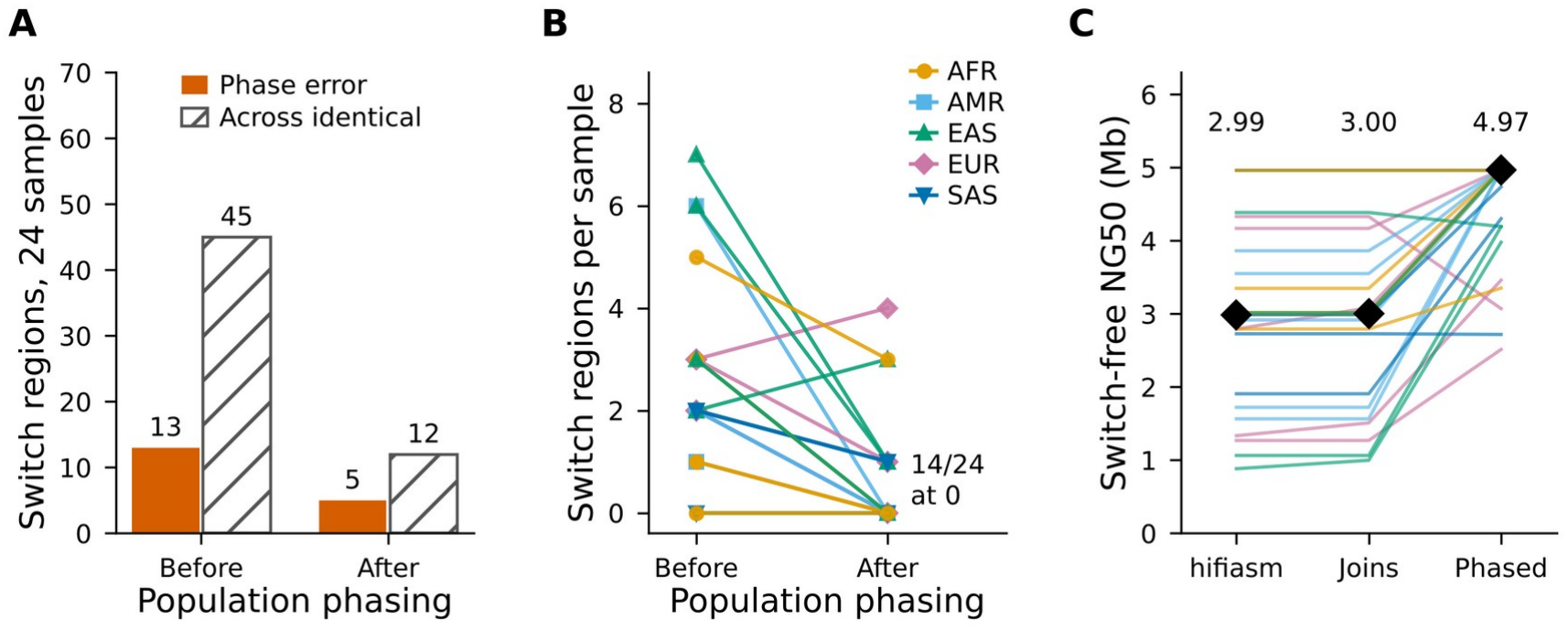
MHC phase against same-sample reference assemblies (24 controls). **A** Switch regions by kind, before and after population phasing; a phase error lies in heterozygous sequence, the others cross identical stretches of ≥20 kb. **B** Switch regions per sample; 14 of 24 have none after phasing. **C** Switch-free NG50 by stage; diamonds are medians. Base accuracy of each haplotype is in Additional file 1: Fig. S3.

**Fig. 3.**
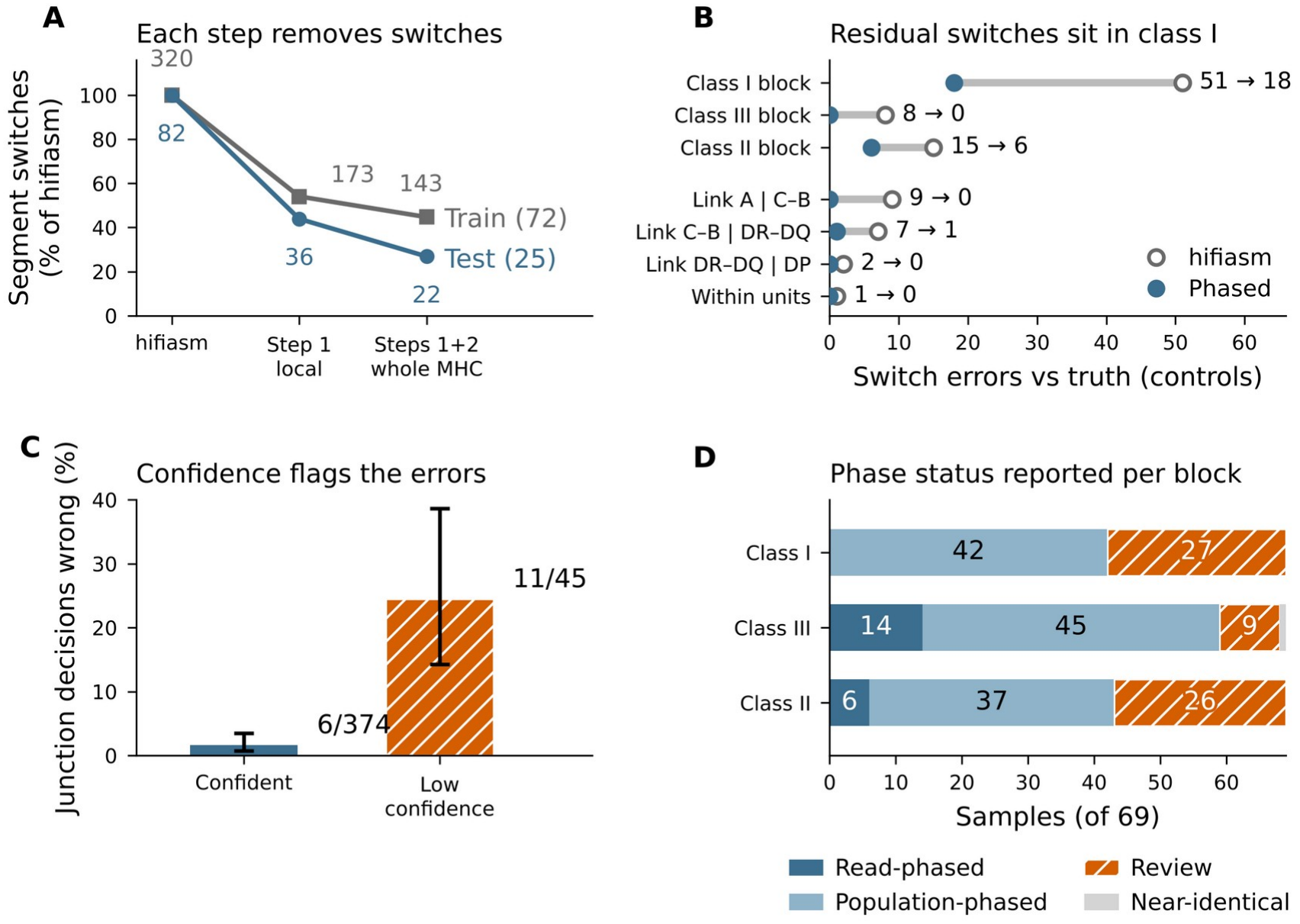
MHC population phasing. **A** Segment switch errors against truth as a share of the hifiasm count, in the 72 tuning samples and the 25 held-out test samples, after each step. **B** Switch errors per class block and per HLA unit link, as assembled and after phasing. **C** Junction decisions that were wrong, by confidence class; bars are 95% Wilson intervals. **D** Phase status of each class block across the 69 samples.

### Calibration

Each junction decision is returned with a confidence, and that confidence separates the errors: decisions classed confident were wrong 7 times in 375 (1.9%) against 10 in 44 (22.7%) for low-confidence decisions, a twelvefold difference (Fig. 3C). The uncertain minority can therefore be identified without knowing the truth, and each class block is returned labelled read-phased, population-phased or flagged for review (Fig. 3D).

### Trio validation

The two trios provide a check independent of any published assembly. Both children were Mendelian-consistent at all 24 evaluable MHC genes. Parent-of-origin tracks built from 12,236 and 9,371 informative heterozygous sites found no phase error within heterozygous sequence and three switches across identical stretches. Applying the calibrated error rates above to the junctions in these two samples predicts 0.81 switches, so three is a small excess, and all three fall on the decision the model already marks as the hard one — a join across sequence the reads cannot phase.

### Phasing accuracy is limited by the panel, not by the reads

The two applications for phasing scale differently. Read-based phasing is saturated: every sample carries identical stretches in class I that exceed read length, and deeper sequencing cannot bridge them. Panel-based phasing is not, because the mosaic model resolves a junction by finding panel haplotypes that resemble the candidate joins, and that resemblance improves as the panel grows. Because the model favors joins resembling haplotypes already represented, the gain from an enlarged panel should be largest for the populations least represented in HPRC and HGSVC, and accuracy for an individual should depend less on total panel size than on how many panel haplotypes share that individual’s ancestry.

### Panel phasing helps only where the region is polymorphic but not duplicated

Perhaps contrary to expectations, applying the same panel and scoring as in the MHC made phase worse or left it unchanged when applied to the other regions (Table 2): on control junctions, adopting the panel’s proposed swaps would have changed the LRC from 74 of 90 correct joins to 62 of 90, TCRB from 48 of 56 to 47 of 56, and FCGR from 18 of 21 to 18 of 21. In no region did the panel improve on the assembly.

**Table 2.** Why a population panel was applied to the MHC only.

| Region | 1 kb windows duplicated | Correct joins at control junctions, as assembled | If the panel’s swaps were applied | Panel used |
|---|---|---|---|---|
| MHC | 2.5% | – | switch regions 16 → 6 | yes |
| LRC | 8.2% | 74/90 | 62/90 | no |
| TCRB | 0.3% | 48/56 | 47/56 | no |
| FCGR | 54.3% | 18/21 | 18/21 | no |
| IGHC | 41.4% | not scored | not scored | no |

The explanation is sequence context rather than panel size. Matching a junction requires distinctive flanking sequence, and in FCGR 54.3% of 1 kb windows are duplicated elsewhere in the region, in IGHC 41.4%, against 2.5% in the MHC. Junction flanks in these regions sit inside duplications, where they match many panel positions equally well, and the panel haplotypes themselves frequently differ in gene content, so the mosaic being fitted may not contain the structure being resolved. Population phasing was consequently applied to the MHC only. IGHC was not scored against the panel: 41.4% of its 1 kb windows are duplicated, and class-switch deletions in the cell lines leave part of the locus missing on 39 of 138 haplotypes. The rule we expect to generalise is that a panel can rescue long-range phase in a region that is highly polymorphic but not duplicated: what makes the MHC tractable is not its polymorphism, which the other regions share, but that its polymorphism is unique sequence.

### Read depth requirement

Reads from nine controls were subsampled and the entire workflow rerun at each depth. At 10x MHC depth only 3 of 9 samples assembled completely, with 95 phase errors among them; from 15x to 30x, 8 of 9 were complete; at 40x all 8 evaluable samples were complete, with two switch regions and no phase error at all (Additional file 2: Table S4; Additional file 1: Fig. S2). Thirty to 40x MHC depth is the working requirement, met by ordinary whole-genome HiFi sequencing at 30x without region-specific enrichment.

### The assembled MHC carries sequence that allele-level typing does not reach

#### Concordance with existing typing

Typed directly from the assemblies, every comparable genotype agreed with the same samples’ published assemblies: 72 of 72 classical class I, 153 of 153 classical class II and 562 of 562 other MHC genotypes at protein level, and 701 of 701 at three-field resolution (Additional file 1: Fig. S4A). Against published 1000 Genomes HLA types for 29 samples, 261 of 261 genotypes agreed at two fields and 260 of 260 at three. The first typing had three discordances (NA19084 DRB1 and DRB3, HG00138 DPB1), all false homozygous calls where the allele-binned hap2 rebuild had copied hap1, while the reads in each case carried both alleles (Additional file 1: Fig. S4B). hifiasm’s own hap2 sequence, supported by the reads, was restored at those loci and all calls were regenerated; none of the discordances reflected a failure to recover the underlying sequence.

#### Sequence absent from the allele databases

Across the 47 1KGP-PacBio samples, 912 haplotype allele calls had no exact match in IPD-IMGT/HLA: 208 new at protein level, 117 synonymous and 587 — 64% of the total — differing only in non-coding sequence (Additional file 1: Fig. S4C). All 125 novel calls at the classical HLA genes were new only in non-coding sequence: at the loci typed most intensively for four decades, essentially all remaining novelty lies outside the exons that typing reads. Two haplotypes can therefore carry what every assay in current use reports as the same allele while differing across kilobases of intronic and flanking sequence, including the regulatory regions that set expression level.

#### The class blocks are not equivalent units

The three class blocks differ several-fold in the density of variation they carry: 3.2 heterozygous sites per kb in class I, 1.57 in class III and 8.24 in class II. Because read-based phasing succeeds in proportion to heterozygosity, that gradient propagates into how each block is phased. Switch errors against truth fell from 51 to 18 in class I, from 8 to 0 in class III and from 15 to 6 in class II, and the share of samples whose block was read-phased rather than panel-phased followed the same ordering: class III 14 of 69, class II 6 of 69, class I none. Class I is hardest not because it is least variable but because its variation is interrupted by long identical stretches, so any quality metric applied region-wide is dominated by whichever block behaves worst.

### The same reads resolve four further regions, including both sides of one interaction

#### FCGR: structure and function on the same haplotype

The Fc gamma receptor cluster arises by non-allelic homologous recombination between two near-identical 80 kb segments, so gene content itself varies between haplotypes. All 94 1KGP haplotypes spanned *FCGR2A* to *FCGR2B* without a gap and carried five distinct gene orders (Additional file 2: Table S2); against the controls the structure matched the paired published haplotype in 47 of 48, and all four trio child haplotypes were identical to a parental haplotype.

Because the haplotype is contiguous, every gene copy was genotyped in place, so each functional variant is assigned to a known copy of a known gene on a known haplotype rather than to a diploid pool. The variants typed were *FCGR2A* H131R, *FCGR3A* F158V, *FCGR3B* HNA-1, *FCGR2C* Q57X with both open reading frames, *FCGR2B* I232T, and the *FCGR2B* and *FCGR2C* promoter haplotypes, which together produced 42 distinct functional haplotypes among the 94. Among the 47 individuals, 13 carried an *FCGR3B* copy number other than two and 5 a classical *FCGR2C* open reading frame, and the per-haplotype ratio of activating to inhibitory receptor genes was 3:1 on 71 haplotypes, 4:1 on 15 and 2:1 on 8, so roughly a quarter depart from the canonical dosage. These variants are largely independent: the strongest cross-gene association was *FCGR2C* −386C with the *FCGR2B* 2B.4 promoter at *r*² = 0.62, and 27 of 31 cross-gene pairs had *r*² below 0.2, so *FCGR2A*-131, *FCGR3A*-158, *FCGR3B* HNA-1 and *FCGR2B*-232 cannot be inferred from one another or imputed from a tag variant.

#### IGHC: germline structure separated from somatic rearrangement

Of the 94 1KGP haplotypes, 67 gave a complete germline structure on a single contig (Additional file 2: Table S3), and in the controls the germline structural variants matched the published assemblies in 19 of 24 samples. Class-switch deletions acquired during culture had removed part of the locus on 39 of 138 haplotypes, with γ1 the commonest target and almost every junction in Sμ. These are somatic events in the cell line, not germline polymorphism, and we report them separately; recognising them at all requires the assembled haplotype, since a typing assay would see only that the gene failed to amplify.

The IgG subclass allotypes were resolved as linked allele haplotypes, which is how they are inherited and not how they are usually measured. IGHG3 and IGHG1 travel together, with G3*11/12 · G1*03 on 19 haplotypes and G3*14 · G1*02/15/16 on 13; IGHG2 and IGHG4 behave the same way, with G2*03/19 · G4*01 on 34. The pairings differ between continental groups: G3*11/12 · G1*03 accounted for 9 of 15 AMR haplotypes and 8 of 16 EUR but none of the 14 AFR, where G3*10 · G1*05 was commonest. The 51 germline haplotypes with the canonical structure resolved into 48 distinct haplotypes, and G1*02/15/16 was carried on at least four distinct IGHG3–IGHG1 pairings, so an IgG1 allotype name does not identify the haplotype it sits on.

#### FCGR and IGHC as receptor and ligand in the same individuals

These loci encode the two sides of one interaction: the Fc gamma receptors bind the IgG Fc region, and variation on either side alters the affinity of the pair. They lie on different chromosomes and are measured, when measured at all, by different assays, so the joint genotype has not previously been described. Here both are resolved as phased haplotypes in the same 47 people from the same reads, and each side is close to unique: 42 distinct functional FCGR haplotypes among 94, and 48 distinct extended IGHC haplotypes among the 51 with the canonical structure.

Twenty-eight individuals had both FCGR and both IGHC haplotypes completely called, giving the joint receptor–ligand genotype (Fig. 4). The two sides vary independently, as their position on different chromosomes predicts: carrying the higher-affinity *FCGR3A* V allele was unrelated to carrying IGHG1*03, with 16 V carriers and 12 IGHG1*03 carriers among the 28 (Fisher exact *P* = 1.00). With 28 individuals this test would detect only a strong association, so the result is consistent with independence rather than proof of it. Among the 28 there were 26 distinct receptor profiles and 27 distinct ligand profiles, but all 28 joint profiles were distinct: no two people shared both their Fc gamma receptor genetics and their IgG constant-region genetics. A study that stratifies on *FCGR3A* alone, as most antibody-response studies do, is sampling the ligand side at random within each stratum.

**Fig. 4.**
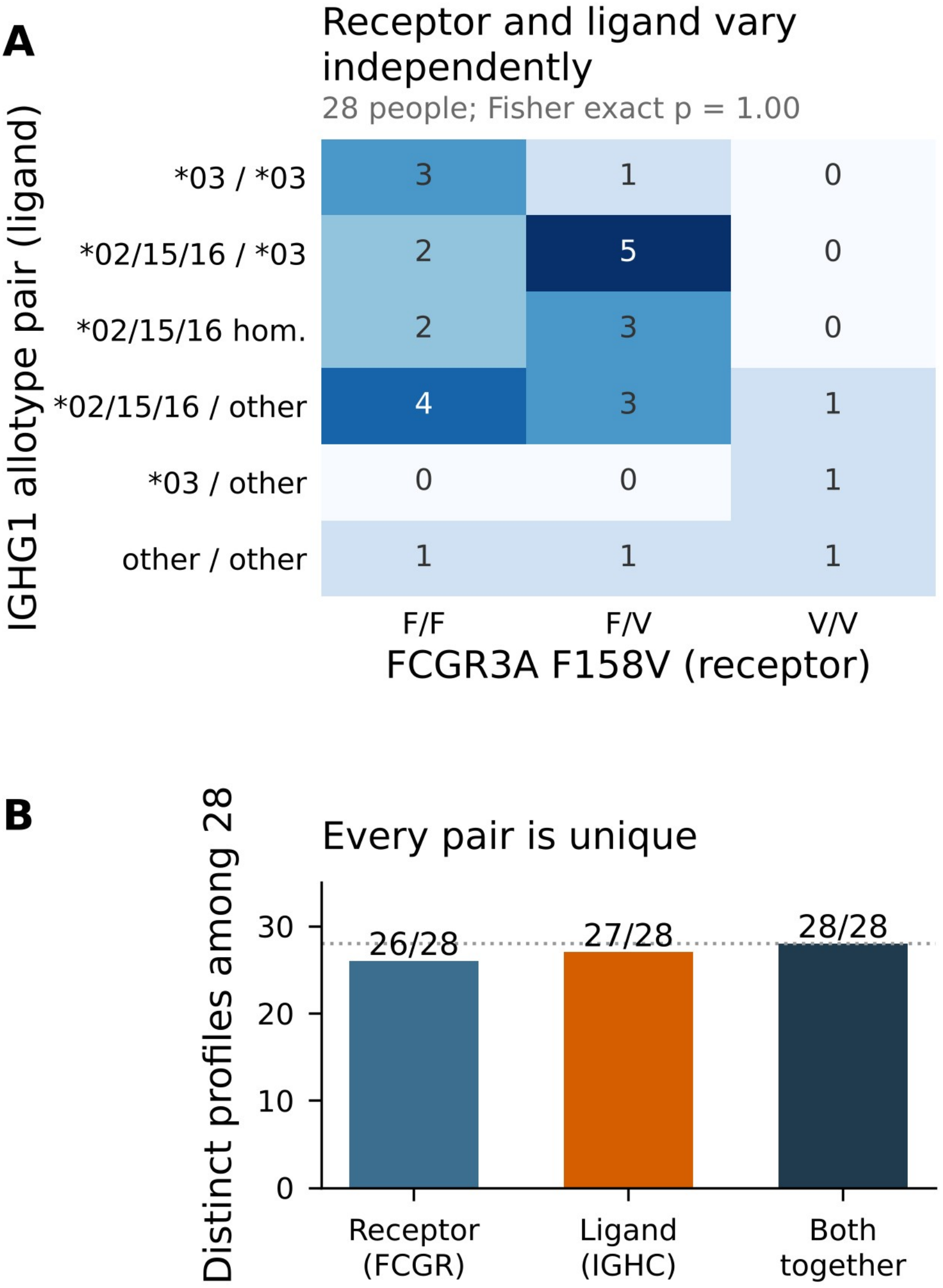
Receptor and ligand genetics in the same individuals. **A** The 28 people with both FCGR haplotypes and both IGHC haplotypes completely called, by FCGR3A F158V genotype (receptor) and IGHG1 allotype pair (ligand); numbers are people. Collapsed to FCGR3A V carriage against IGHG1*03 carriage, the two are unrelated (Fisher exact odds ratio 0.92, *P* = 1.00). **B** Distinct profiles among the same 28 people. Receptor = the FCGR2A, FCGR3A,FCGR2B, FCGR3B and FCGR2C calls with receptor dosage; ligand = the diploid IGHG1, IGHG2, IGHG3 and IGHG4 genotypes. All 28 joint profiles are distinct.

### LRC and TCRB

Both are reported in full in Additional file 2. In the LRC the KIR block was a single piece on every haplotype, with 17 gene-content haplotypes, cAtA commonest, and 86 distinct full KIR allele haplotypes among 94; KIR typing agreed with published typing at 323 of 323 calls and all four trio child haplotypes equalled a parental one. Phase between LRC blocks is not recoverable: joins across the 408 kb repeat were correct in 9 of 19 controls, indistinguishable from chance. TCRB was the most tractable region, 138 of 138 haplotypes in one contig, QV 57.3, no phase switch in any control; the TRBV4-3/TRBV6-2/TRBV3-2 insertion absent from GRCh38 was on 33 of 94 haplotypes, and 178 distinct alleles were seen, 41 novel.

### How much variation a single-variant stratification discards

What a shared marker implies about the rest of the region is consistent across all five regions (Table 3; Fig. 5). A full haplotype is every gene call of that region on one assembled haplotype, at two-field resolution for the MHC; for FCGR it is a person’s diploid structure with every functional variant. IGHC counts the germline haplotypes with the canonical structure.

**Fig. 5.**
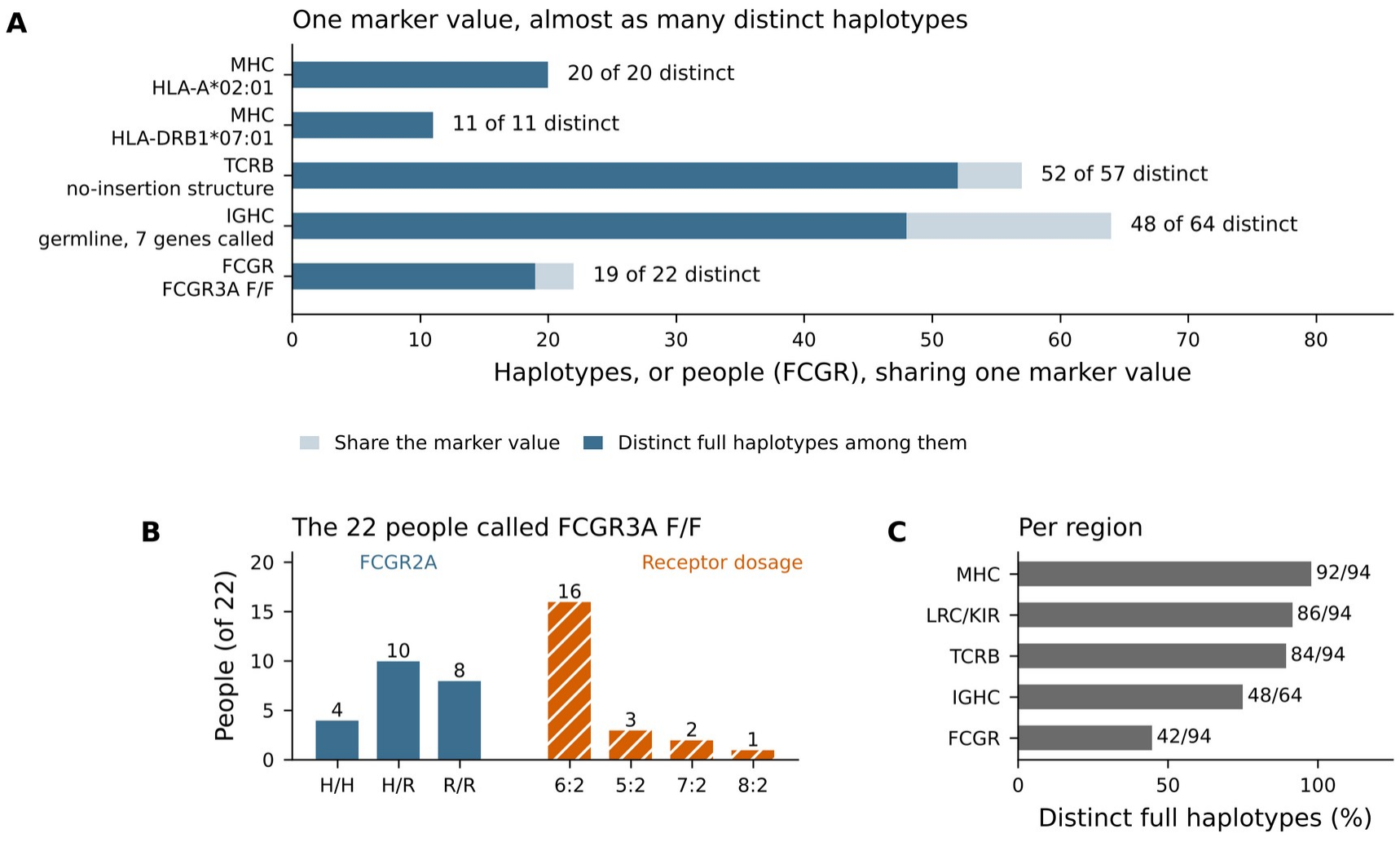
The resolution gap: what a single marker reports and what the haplotype carries. **A** For one common value of the marker used conventionally in each region, the haplotypes (or people, for FCGR) sharing it and how many distinct full haplotypes they carry. A full haplotype is every gene call of that region on one assembled haplotype; for FCGR it is one person’s diploid structure plus every functional variant. IGHC counts the 51 germline haplotypes with the canonical structure. **B** The 22 people genotyped FCGR3A F/F, by FCGR2A genotype and by ratio of activating to inhibitory FCGR gene copies. **C** Distinct full haplotypes as a percentage of haplotypes observed in each region.

**Table 3.**
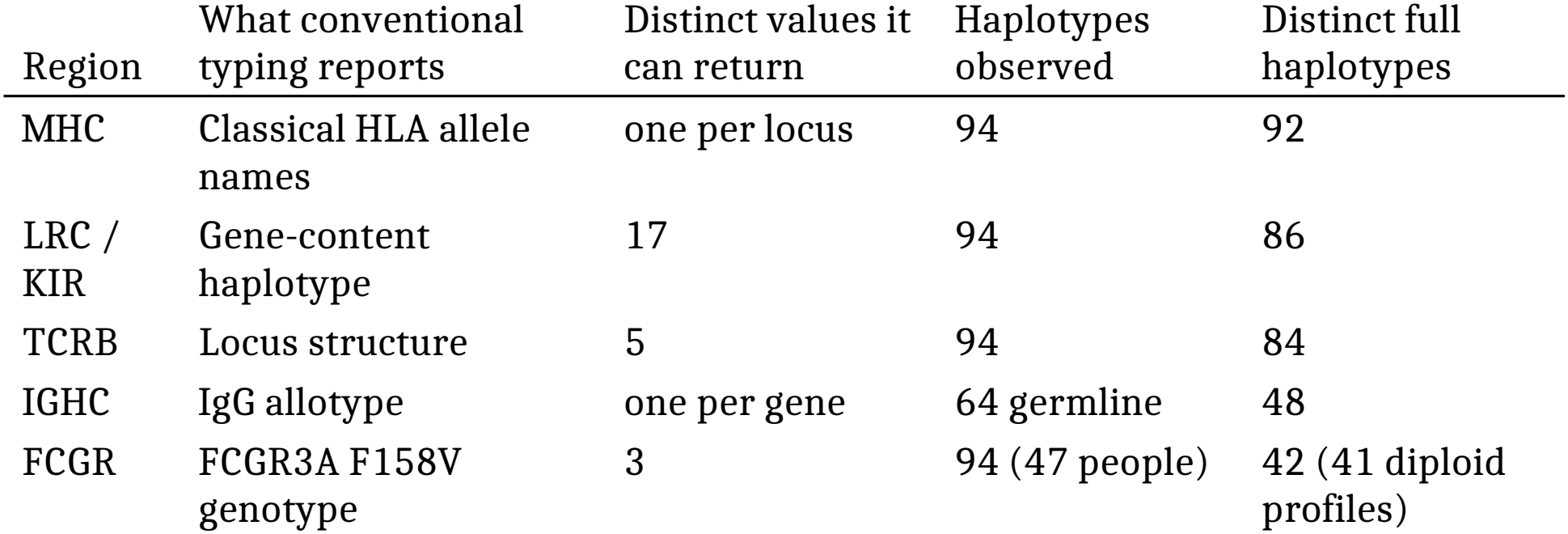
The resolution gap across the five regions.

### The assembled haplotype is close to unique

Of 94 MHC haplotypes, 92 carried a distinct combination of alleles across the region’s 40 class I and class II genes. The same held at KIR, where 86 distinct allele haplotypes were resolved among 94, built from 63 distinct centromeric and 42 distinct telomeric halves, against the 17 gene-content haplotypes that KIR typing reports from the same material. TCRB gave 84 distinct of 94, and of the 51 IGHC germline haplotypes with the canonical structure, 48 were distinct. FCGR was lowest at 42 of 94, which reflects its definition on a small set of functional variants rather than lower diversity.

#### Sharing a marker implies almost nothing about the rest

The 20 haplotypes carrying HLA-A*02:01, the commonest class I allele and among the most frequently used stratifying variables, carried 20 distinct MHC haplotypes. The same held at every classical locus examined: HLA-C*04:01, 19 distinct of 19; HLA-DQB1*05:01, 16 of 16; HLA-DRB1*07:01, 11 of 11; HLA-B*35:01, 9 of 9. HLA-DPB1*04:01 was the single partial exception, at 18 of 19. Outside the MHC the pattern repeats: among TCRB haplotypes sharing the GRCh38 structure, 52 of 57 were distinct, and among IGHC germline haplotypes sharing the canonical structure, 48 of 51 (Fig. 5A).

### What this means for a study design

FCGR makes the consequence concrete, because there the stratifying variable is a genotype and the locus is small enough to describe completely. Of the 47 individuals, 41 carried a distinct diploid FCGR profile once structure, copy number and every functional variant were counted together. The 22 genotyped F/F at *FCGR3A* — one stratum in a conventional analysis, treated as homogeneous by design — carried 19 distinct haplotype pairs. They differed at *FCGR2A* (H/H 4, H/R 10, R/R 8), at *FCGR2B* I232T (I/I 14, I/T 8), and in receptor dosage, with four ratios of activating to inhibitory gene copies: 6:2 in 16 people, 5:2 in 3, 7:2 in 2 and 8:2 in 1 (Fig. 5B). The 20 F/V individuals carried 17 distinct pairs. A stratum defined by *FCGR3A* genotype is not a group of comparable individuals; it is a group that agrees at one position.

#### This variation cannot be recovered indirectly

Imputation from the stratifying variant will not retrieve it, because the variants are not in linkage: 27 of 31 pairs of functional variants in different FCGR genes had *r*² below 0.2. Nor is it recoverable from allele names in the MHC, where the variation distinguishing haplotypes that share an allele lies largely in non-coding sequence that exon-based typing does not read. This is a result about resolution, not about any clinical endpoint, which a cohort of 69 cannot test: the variation exists, it is substantial, it is invisible to the assays in current use, and that it is now measurable.

## Discussion

This study set out to establish that with modest effort, it is possible to assemble complete phased haplotypes from the most complex regions of the human genome. One HiFi dataset per person, at the coverage an ordinary whole-genome run already delivers and with no parental, Hi-C or ultra-long data to support it, was sufficient to reconstruct five immune gene regions as phased haplotypes. What this produces is not only a more accurate version of immune gene typing but a more complete view of immune response genetics in total: the haplotype itself, complete with all the essential allelic detail directly available.

For the MHC, phase came from two sources, and which applies is decided by the sequence rather than by the method: a read observes phase wherever the two haplotypes differ within its span, and a panel must supply it where they do not. Current HLA typing makes the same division, reading selected exons and taking the phase between them from population frequencies. Part of the output is therefore observed and part inferred — gene content, full-length alleles, structural variants and the local units clinical practice treats as single entities on one side, the long-range joins between those units on the other — so we label each block with which of the two it is rather than reporting one quality value per sample.

The two sources also scale differently. Read-based phasing is at its limit: every sample carries identical stretches in class I longer than any HiFi read, and more sequencing of the same kind will not change that. Panel-based phasing is not at its limit, because it resolves a junction by matching the candidate joins against panel haplotypes, and the matching improves as the panel grows. The accuracy reported here is therefore a property of a 584-haplotype panel rather than of the data, and should improve as complete MHC haplotypes accumulate — most for the ancestries now least represented, since what matters is not the panel’s size but how many of its haplotypes share an individual’s ancestry. Further out, a panel large enough might let the same mosaic model predict phase from SNP or short-read data rather than assemble it — a direction this work points to rather than a result it establishes.

That the panel failed in the other four regions is the more useful result, because it shows what the MHC case depends on. Matching a junction requires distinctive flanking sequence. In regions built from segmental duplications the flanks lie inside the duplication and match many panel positions equally well, and the panel haplotypes themselves often differ in gene content, so the structure being resolved may not be in the panel at all. What makes the MHC tractable is not that it is polymorphic — all five regions are — but that its polymorphism lies in unique sequence. The duplicated fraction of a region therefore predicts whether the method will work there, before any benchmark is available. It also sets how such regions should be reported: an order asserted across a duplication by statistical means should count as unsupported until an independent measurement confirms it, which is why we report the LRC as separately phased blocks.

FCGR and IGHC illustrate what becomes askable once both sides of an interaction are assembled from the same reads. They encode the Fc gamma receptors and the IgG constant regions whose affinity for them determines therapeutic antibody effect, they lie on different chromosomes, and they are measured by different assays when measured at all — copy number by quantitative PCR on one side, allotype by serology or targeted sequencing on the other — so a study that characterizes either side well is usually blind to the other. Resolving both from one dataset makes the joint receptor–ligand genotype available for the first time, and the first thing it shows is that the two sides vary independently and that their combination is close to unique, so stratifying on the receptor variant leaves the ligand sampling at random within each stratum. Whether that matters for affinity is a separate question, and the measured evidence is narrower than the genetics: across all 27 IgG allotypes assayed against FcγRIIIa, allotype altered binding and antibody-dependent cytotoxicity only within IgG3, through CH2 and hinge differences, while IgG1, IgG2 and IgG4 allotypes behaved alike within their subclass [18]. The pairing of a receptor variant with an IgG1 allotype therefore has no demonstrated affinity basis at present. What the joint genotype provides is the measurement that would let such a hypothesis be tested on the relevant unit rather than assumed from one side of it. The MHC and LRC supply a second such pair, KIR and its HLA class I ligands, whose interactive combinations have been profiled against progression to type 1 diabetes by the same approach [33]; here both sides are assembled rather than typed.

The quantitative claim we would stand behind concerns resolution. An assembled haplotype in these regions is nearly always unique, and the single markers that immunogenetic studies rely on do not come close to identifying it — not in the MHC, where sharing a classical allele leaves the rest of the region unconstrained, and not at FCGR, where a genotype that defines a stratum in antibody-response studies leaves structure, copy number and every other functional variant unspecified. The variation this leaves unmeasured cannot be recovered by inference either, because the functional variants within FCGR are not in linkage with one another and the sequence distinguishing MHC haplotypes that share an allele is largely non-coding. A cohort of 69 cannot test whether any of it affects a clinical endpoint, and we make no such claim. The claim is prior to that one: the variation exists, it is substantial, it is invisible to the assays currently used to define strata, it is not retrievable by imputation from those assays, and it can now be measured. Whether it accounts for part of the unexplained variance in antibody-response and transplantation studies is a question that could not previously be posed, and now can be.

With that consideration, it is worthwhile to point out that the cost of doing this could soon come close to the cost of the typing it would replace. At the current state of the art for PacBio data generation, a whole genome at sufficient depth is two runs on a Vega system; and if physical enrichment methods were available to concentrate the targeted regions —0.3% of the genome — even tenfold before sequencing, the complete set of fully phased data presented here would approach the cost of allele-level HLA typing alone.

In application, the scale of what remains unresolved in this region is worth stating plainly. In a systematic analysis of 4,155 published genome-wide association studies, the MHC was the most pleiotropic locus in the human genome, carrying 441 trait-associated loci drawn from 213 traits across 23 trait domains — more than any other region, and by a wide margin [34]. Those authors attribute part of the count to the region’s long-range linkage disequilibrium and to the overlap of independent signals from different traits, and that caveat is the problem itself rather than an artefact of counting: an association statistic identifies an interval of high linkage disequilibrium, and within such an interval the variant that is measured and the variant that acts need not be the same. Type 1 diabetes shows what that costs over time. The association was reported in 1974 [35]; the MHC accounts for roughly half the genetic risk and remains the largest association signal in the disease; and the most thorough fine-mapping of the region localised the signal to three amino acid positions in HLA-DQβ1 and HLA-DRβ1 that together account for 26.9% of phenotypic variance — but did so on imputed classical alleles, with the authors stating that linkage disequilibrium across the 4 Mb region makes the specific risk variants hard to pinpoint, and that the trans-encoded DQ heterodimer their analysis implicates could equally be explained by other allele pairs in linkage with it [36]. The strongest single effect in the disease is in any case not an allele but a genotype: DR3/DR4 heterozygotes carry about twice the risk their two haplotypes predict additively (odds ratio 30.42 against 15.51 expected). That is a claim about what one person’s two haplotypes jointly encode — which molecules can be assembled from chains contributed by each — and therefore a claim about phase, tested so far on imputed allele names rather than on observed sequence. Fifty cases and fifty ancestry-matched controls, sequenced and phased as described here, would cost a small fraction of what has already been invested in this question: the most recent genetic study of the disease analysed 61,427 participants [37], and the cases, controls and their existing HLA types are already in hand in the collections those studies assembled. What such a set would return is every risk haplotype at full length — the non-coding and non-classical sequence carried alongside DR3 and DR4, the gene content and structural variation between them, and the phase relationship between the class II and class I associations on each chromosome. A hundred genomes cannot test association and we do not propose them for that; the cohorts for testing already exist. What they would supply is the catalogue of what actually differs among the haplotypes those cohorts have been stratifying by name, and the phase that the leading mechanistic hypothesis has required since it was proposed.

Several limits bound what these results support, and they bear on different conclusions. The benchmarking rests on 24 control samples and two trios, which establishes that the workflow recovers known sequence but gives no per-population error rate, and only three comparisons are independent of our own reads: the two controls sequenced separately (HG01258, HG01530; 98 of 98 HLA and KIR genotypes concordant), the 1000 Genomes HLA types, and the two trios. The allele-binned hap2 rebuild behind the three typing discordances left one residual outside the typed genes: three rebuilt hap2s (HG00138, HG00459, HG03804) carry one more C4/RCCX module than hifiasm’s hap2, which reads cannot span, so their C4 copy number is uncertain and C4 was not compared. HG00459 and HG03804, with NA19084 from the typing discordances, are among the least heterozygous samples in the cohort (Methods), so the defect falls where allele binning has least to work with rather than arbitrarily.

The IGHC germline conclusions rest on the 67 haplotypes with a complete structure, and class switching in the cell lines removes haplotypes non-randomly with respect to the genes of interest, so those frequencies should not be read as population frequencies. Finally, panel phasing pulls rare extended haplotypes toward common ones by construction, which does not affect the gene content or allele calls but does make panel-phased long-range joins unsuitable for haplotype-frequency, linkage and recombination analysis; those should be restricted to read-phased or confidently phased blocks, or validated against parental or Hi-C data. That restriction is also why we do not report how much of a haplotype’s functional content the classical allele names predict: the measurement needs phase the panel did not supply, because the panel encodes the associations under test, and read-supported phase spans a whole class block too rarely to provide it — in class I, never. Settling that will take a larger set of panel-free haplotypes, or a unit of measurement finer than the block.

## Conclusions

Whole-genome HiFi sequencing at 30 to 40×, with an assembly and phasing workflow that reports for each block whether its phase was observed or inferred, resolves complete phased haplotypes of five immune gene regions in heterozygous individuals. One dataset then supplies gene content, full-length alleles, structure and phase across all five, at a cost that targeted enrichment could bring close to typing one of them, and resolves both sides of two receptor–ligand systems in the same person as complete haplotypes rather than as typed markers: the Fc gamma receptors with their IgG ligands, and the KIR receptors with their HLA class I ligands. The haplotypes it returns are nearly always unique, and the markers that immunogenetic studies use to define strata do not identify them. Phase and allele content are measured rather than imputed, and the linkage reported here shows that imputation could not have recovered them in any case. The regions can now be studied as the units of inheritance and function they are rather than through the names that have stood in for them.

## Methods

This section gives what is needed to follow the results. Every setting, coordinate, probe set, software version and per-sample accession is in the Additional file 3.

### Samples, probes and assembly

We analyzed whole-genome PacBio HiFi reads from 69 individuals, 47 from the 1KGP-PacBio set and 22 from HPRC (Table 1): 17 AFR, 15 AMR, 14 EUR, 12 SAS and 11 EAS, including two complete trios and 25 samples with an independent truth assembly. Reads were recruited with 80-nt probes per region, screened so that no probe matches outside its own region, and supplemented with fill probes designed from HPRC release 2 haplotypes; a further 495 probes from 208 DR53 haplotypes closed the DRB4–DRB1 gap that GRCh38 lacks. A read was kept only if it contained one window of a single probe [38]. Probe-matched reads, not only those confirmed by alignment, were assembled per region with hifiasm 0.25.0-r726 [32] in haplotype-resolved mode without parental or Hi-C data, so that sequence absent from GRCh38 was kept. Where hifiasm’s second haplotype was too short, too similar to the first or more fragmented, it was rebuilt by allele binning, and where the rebuild had copied the first haplotype at a locus whose other allele was in hifiasm’s own second haplotype and carried by the reads, that sequence was restored (Additional file 3); switches inside contigs were corrected where spanning reads were consistently in trans, which on 87 HPRC trio samples was right 74 times and wrong 11 in the MHC and right 32 times with no error in the LRC and TCRB. Allele binning has least to work with where the two haplotypes are most alike: HG00459, HG03804 and NA19084 rank first, second and fourth of 69 for fewest heterozygous sites per kb across the MHC, and HG00459 carries 2,820 kb identical between its two haplotypes against a cohort median of 170 kb.

Contigs of one haplotype were joined only with read support, by fills of stretches hifiasm built once, overlap merges, local reassembly across a heterozygous gap and terminal extension along a homozygous stretch, each logged with its evidence. Two kinds of join were made for contiguity alone and are reported as such: an AT-rich repeat at chr6:28.71 Mb, and the two tandem repeats of about 133 and 408 kb in the LRC, where hifiasm’s pairing matched the HPRC assemblies in 73% and 63% of control haplotypes. LRC phase is therefore reported in three blocks.

### Population phasing

The panel was 584 MHC haplotypes from HPRC release 2 (231 samples) [28] and HGSVC3 (61 further samples) [27], with each sample’s own 1000 Genomes family always excluded. A junction was any identical stretch of at least 10 kb between hap1 and hap2 inside jointly covered sequence and away from contig ends; the cohort had 1,136. Locally, every keep/swap combination of a cluster was scored over its flanks and the islands between its stretches as the sum of exp(−*d*/τ) over panel haplotypes, and applied when it beat keeping all by log_10_ ≥ 3. Each haplotype was then modeled across the whole 4.97 Mb as a mosaic of panel haplotypes under a Li–Stephens copying model [39], and a greedy search flipped everything right of a cut while the joint likelihood improved; each swap cut both contigs at a shared 40-mer inside the identical stretch, so no bases were lost or duplicated. A decision was confident when panel support was log_10_ ≥ 3 and the refinement agreed. Settings were chosen on 72 HPRC trio samples and tested on 25 controls sharing no sample and no family with them; three settings fixed in earlier work on a set overlapping 20 of those controls may make them slightly optimistic. Population phasing was applied in the MHC only; in the LRC, FCGR and TCRB each junction was scored and a swap flagged but not applied, and IGHC was not scored.

### Typing, accuracy and phase

Haplotypes were annotated with Immuannot [40] against IPD-IMGT/HLA 3.59.0 and IPD-KIR 2.13.0 [41] and compared with the HPRC release 2 calls, which use the same releases: HLA at three fields, KIR at five digits, a genotype concordant when both alleles agreed and a gene absent from a haplotype counted as an allele. An unnamed novel allele matched an HPRC novel allele when our gene sequence occurs exactly in the HPRC haplotype. HFE and C4 were not compared, and external typing used 1000 Genomes HLA types [42]. FCGR copies and their functional variants were called from protein alignment [43] on each contig, so every variant is phased by the copy that carries it; IG and TR V, D and J genes were called with Digger [44].

QV was computed from edits against the matched HPRC haplotype in 10-kb windows, each window assigned to the closer HPRC haplotype and used only when it won clearly; ties and unaligned windows were excluded and no other mask applied. A switch was a change in which truth haplotype ours followed, counted once across the pair; a switch pinned to ≤ 10 kb of heterozygous sequence was a phase error, and one across an identical stretch of ≥ 20 kb a switch across an identical stretch. Switch-free NG50 cut contigs at every switch region and took the length at which pieces that long cover half of 4.97 Mb. For samples without truth, a risk model gave each identical stretch the switch rate observed in the controls for its length, plus phase errors at 0.049 per Mb of heterozygous sequence. For the depth titration, reads of nine controls were subsampled by a hash of read name, so lower depths are subsets of higher ones, and the whole workflow was rerun. Intervals on proportions are 95% Wilson intervals.

### Haplotype uniqueness

A full haplotype was the ordered string of that region’s gene calls on one assembled haplotype: all 40 MHC genes at two-field resolution, the centromeric and telomeric KIR allele halves, the TRBV/D/J allele string, and the seven IGHC constant-gene calls. For FCGR, where the conventional marker is a diploid genotype, the unit was one person’s diploid profile: structure class, gene copy numbers and every functional variant. Haplotypes were grouped by the conventional marker value and the distinct full haplotypes within each group counted. Counts are of observed distinct values, not estimates of diversity, and are bounded by the cohort size.

## Additional files

### Additional file 1

Supplementary figures. Fig. S1, residual MHC switches follow identical stretches; Fig. S2, effect of read depth on the MHC; Fig. S3, base accuracy of the assembled MHC haplotypes; Fig. S4, MHC allele typing against published assemblies.

### Additional file 2

Supplementary tables. Table S2, FCGR structural haplotypes; Table S3, IGHC germline structures and IgG allotype pairings; Table S4, MHC haplotypes at lower read depth; Table S5, assembly and accuracy of the five regions. Table S1, the read data used for each sample, is in Additional file 3.

### Additional file 3

Supplementary methods. Region-specific settings, probe and recruitment rules, per-sample accessions and Table S1.

## Declarations

### Ethics approval and consent to participate

All sequencing data analyzed are publicly available from the 1000 Genomes Project and the Human Pangenome Reference Consortium. No institutional approval was required.

### Consent for publication

Not applicable.

### Availability of data and materials

All input reads are public. HiFi reads: HPRC, SRA BioProject PRJNA701308 (and PRJNA731524); 1KGP-PacBio, s3://1000g-ont/1KGP_PacBio_WGS/ (1000 Genomes Long-Read Sequencing Consortium). Per-sample SRA accessions (HPRC) and run names with file paths (1KGP-PacBio) are in Additional file 3 (Table S1); the 1KGP-PacBio HiFi runs are not yet in an INSDC archive. Truth and panel assemblies are HPRC release 2 [28] and HGSVC3 [27]; HPRC release 2 HLA and KIR calls are at Zenodo 15285071. The assembled haplotypes (FASTA and annotated GenBank-format files), per-haplotype and per-junction QC, and benchmark tables are deposited at Zenodo with a README, checksums and the per-sample read sources; the Zenodo DOI will be added to this record once the deposit is public. GenBank accepts assemblies of another group’s reads only as third-party assembly (TPA) records that cite the archive accessions of those reads; the 1KGP-PacBio haplotypes not already represented in HPRC or HGSVC3 will therefore be submitted to GenBank once the 1000 Genomes Long-Read Sequencing Consortium has deposited the HiFi runs in SRA/ENA, and the GenBank accessions will be added to the Zenodo record. Workflow code and the frozen run configuration will be released on GitHub under an OSI-approved open-source license and archived at Zenodo; the repository URL, release tag and archive DOI will be added to this record.

## Authors’ contributions

C.-W.P. and D.E.G. conceived the study and designed the analyses. C.-W.P. developed the computational workflows and performed the data capture, haplotype assembly and verification. C.-W.P. and D.E.G. analyzed the sequence data, including all comparisons and annotations. D.E.G. supervised the study and acquired funding. D.E.G. wrote the draft manuscript. Both authors reviewed, edited and approved the manuscript.

## Supporting information

all supplementary files

## Acknowledgements

We thank the individuals who donated samples to the 1000 Genomes Project; this work would not have been possible without their participation. We acknowledge the 1000 Genomes Project Consortium and the International Genome Sample Resource (IGSR) at EMBL-EBI for curating and providing continued access to the panel and its associated population data (59, 60), and the Human Pangenome Reference Consortium. We thank the 1000 Genomes Long-Read Sequencing Consortium (1KGP-LRS) for generating the PacBio HiFi data of the 1KGP-PacBio samples and making them publicly available. During preparation of this manuscript the authors used Claude (Anthropic) and Codex (OpenAI) to assist with drafting and editing of manuscript text, including figure and table legends, to assist with developing and checking analysis code, to check internal consistency across sections, and to suggest structural and analytical revisions. All laboratory work, data generation, statistical analysis and interpretation of results were performed by the authors. The authors reviewed and verified all content and take full responsibility for the published work.

## References

1. The MHC Sequencing Consortium. Complete sequence and gene map of a human major histocompatibility complex. Nature. 1999;401:921–923.

2. Horton R, Wilming L, Rand V, Lovering RC, Bruford EA, Khodiyar VK, et al. Gene map of the extended human MHC. Nat Rev Genet. 2004;5:889–899.

3. Pyo C-W, Guethlein LA, Vu Q, Wang R, Abi-Rached L, Norman PJ, et al. Different patterns of evolution in the centromeric and telomeric regions of group A and B haplotypes of the human killer cell Ig-like receptor locus. PLoS One. 2010;5:e15115.

4. Bruhns P, Iannascoli B, England P, Mancardi DA, Fernandez N, Jorieux S, Daëron M. Specificity and affinity of human Fcγ receptors and their polymorphic variants for human IgG subclasses. Blood. 2009;113:3716–3725.

5. Rowen L, Koop BF, Hood L. The complete 685-kilobase DNA sequence of the human β T cell receptor locus. Science. 1996;272:1755–1762.

6. Hollox EJ, Hoh B-P. Human gene copy number variation and infectious disease. Hum Genet. 2014;133:1217–1233.

7. Rodriguez OL, Safonova Y, Silver CA, Shields K, Gibson WS, Kos JT, et al. Genetic variation in the immunoglobulin heavy chain locus shapes the human antibody repertoire. Nat Commun. 2023;14:4419.

8. Crocchiolo R, Rombolà G. Human leucocyte antigen system and selection of unrelated hematopoietic stem cell donors: impact of patient–donor (mis)matching and new challenges with the current technologies. J Clin Med. 2023;12:646.

9. Dendrou CA, Petersen J, Rossjohn J, Fugger L. HLA variation and disease. Nat Rev Immunol. 2018;18:325–339.

10. Chowell D, Morris LGT, Grigg CM, Weber JK, Samstein RM, Makarov V, et al. Patient HLA class I genotype influences cancer response to checkpoint blockade immunotherapy. Science. 2018;359:582–587.

11. Cartron G, Dacheux L, Salles G, Solal-Celigny P, Bardos P, Colombat P, Watier H. Therapeutic activity of humanized anti-CD20 monoclonal antibody and polymorphism in IgG Fc receptor FcγRIIIa gene. Blood. 2002;99:754–758.

12. Pyo C-W, Wang R, Thomas A, Song Y, Friedman C, Ohm Y, et al. Technology solutions for immune loci: integrated high-resolution KIR genotyping reveals allelic, structural, and KIR–HLA diversity across 24 human populations. bioRxiv. 2026. doi:10.64898/2026.10.22.761185.

13. Ameen R, Titus R, Geo JA, Al Shemmari S, Geraghty DE, Pyo C-W, Askar M. KIR genotype and haplotype repertoire in Kuwaiti healthy donors, hematopoietic cell transplant recipients and healthy family members. HLA. 2023;102:179–191.

14. Hollox EJ, Detering J-C, Dehnugara T. An integrated approach for measuring copy number variation at the FCGR3 (CD16) locus. Hum Mutat. 2009;30:477–484.

15. Jefferis R, Lefranc M-P. Human immunoglobulin allotypes: possible implications for immunogenicity. mAbs. 2009;1:332–338.

16. Zhao LP, Papadopoulos GK, Skyler JS, Parikh HM, Kwok WW, Lybrand TP, et al. Profiling associations between IGHG-FCGR ligand-receptor interactions and disease progression from stage 1 and 2 to stage 3 type 1 diabetes. Diabetes. 2026;75:379–388.

17. Musolino A, Naldi N, Bortesi B, Pezzuolo D, Capelletti M, Missale G, et al. Immunoglobulin G fragment C receptor polymorphisms and clinical efficacy of trastuzumab-based therapy in patients with HER-2/neu-positive metastatic breast cancer. J Clin Oncol. 2008;26:1789–1796.

18. de Taeye SW, Bentlage AEH, Mebius MM, Meesters JI, Lissenberg-Thunnissen S, Falck D, et al. FcγR binding and ADCC activity of human IgG allotypes. Front Immunol. 2020;11:740.

19. Norman PJ, Norberg SJ, Guethlein LA, Nemat-Gorgani N, Royce T, Wroblewski EE, et al. Sequences of 95 human MHC haplotypes reveal extreme coding variation in genes other than highly polymorphic HLA class I and II. Genome Res. 2017;27:813– 823.

20. Jensen JM, Villesen P, Friborg RM, Danish Pan-Genome Consortium, Mailund T, Besenbacher S, Schierup MH. Assembly and analysis of 100 full MHC haplotypes from the Danish population. Genome Res. 2017;27:1597–1607.

21. Chin C-S, Wagner J, Zeng Q, Garrison E, Garg S, Fungtammasan A, et al. A diploid assembly-based benchmark for variants in the major histocompatibility complex. Nat Commun. 2020;11:4794.

22. Garg S, Fungtammasan A, Carroll A, Chou M, Schmitt A, Zhou X, et al. Chromosome-scale, haplotype-resolved assembly of human genomes. Nat Biotechnol. 2021;39:309–312.

23. Li T, Du D, Zhang D, Lin Y, Ma J, Zhou M, et al. CRISPR-based targeted haplotype-resolved assembly of a megabase region. Nat Commun. 2023;14:22.

24. Hu T, Mosbruger TL, Tairis NG, Dinou A, Jayaraman P, Sarmady M, et al. Targeted and complete genomic sequencing of the major histocompatibility complex in haplotypic form of individual heterozygous samples. Genome Res. 2024;34:1500– 1513.

25. Mosbruger TL, Dinou A, Duke JL, Ferriola D, Li Y, Hayeck TJ, Monos DS. Haplotypic resolution of the challenging genomic regions of MHC and KIR using a combination of targeted sequencing and a novel assembly pipeline. Nucleic Acids Res. 2025;53:gkaf441.

26. Liao W-W, Asri M, Ebler J, Doerr D, Haukness M, Hickey G, et al. A draft human pangenome reference. Nature. 2023;617:312–324.

27. Logsdon GA, Ebert P, Audano PA, Loftus M, Porubsky D, Ebler J, et al. Complex genetic variation in nearly complete human genomes. Nature. 2025;644:430–441.

28. Lucas JK, et al. HPRC2: a human pangenome reference with near-complete coverage of common genetic variation. bioRxiv. 2026. 10.64898/2026.07.21.739710.

29. Gao Y, Yang X, Chen H, Tan X, Yang Z, Deng L, et al. A pangenome reference of 36 Chinese populations. Nature. 2023;619:112–121.

30. Nassir N, Almarri MA, Kumail M, Mohamed N, Balan B, Hanif S, et al. A draft UAE-based Arab pangenome reference. Nat Commun. 2025;16:6747.

31. Schloissnig S, Pani S, Ebler J, Hain C, Tsapalou V, Söylev A, et al. Structural variation in 1,019 diverse humans based on long-read sequencing. Nature. 2025;644:442– 452.

32. Cheng H, Concepcion GT, Feng X, Zhang H, Li H. Haplotype-resolved de novo assembly using phased assembly graphs with hifiasm. Nat Methods. 2021;18:170– 175.

33. Zhao LP, Papadopoulos GK, McFarland BJ, Skyler JS, Parikh HM, Kwok WW, et al. Profiling associations of interactive ligand–receptors (HLA class I and KIR gene products) with the progression to type 1 diabetes among seroconverted participants. Diabetologia. 2025;68:2743–2753.

34. Watanabe K, Stringer S, Frei O, Umićević Mirkov M, de Leeuw CA, Polderman TJC, et al. A global overview of pleiotropy and genetic architecture in complex traits. Nat Genet. 2019;51:1339–1348.

35. Nerup J, Platz P, Andersen OO, Christy M, Lyngsøe J, Poulsen JE, et al. HL-A antigens and diabetes mellitus. Lancet. 1974;304:864–866.

36. Hu X, Deutsch AJ, Lenz TL, Onengut-Gumuscu S, Han B, Chen W-M, et al. Additive and interaction effects at three amino acid positions in HLA-DQ and HLA-DR molecules drive type 1 diabetes risk. Nat Genet. 2015;47:898–905.

37. Robertson CC, Inshaw JRJ, Onengut-Gumuscu S, Chen W-M, Santa Cruz DF, Yang H, et al. Fine-mapping, trans-ancestral and genomic analyses identify causal variants, cells, genes and drug targets for type 1 diabetes. Nat Genet. 2021;53:962–971.

38. Bushnell B. BBMap: a fast, accurate, splice-aware aligner. Berkeley (CA): Lawrence Berkeley National Laboratory; 2014. Report No.: LBNL-7065E.

39. Li N, Stephens M. Modeling linkage disequilibrium and identifying recombination hotspots using single-nucleotide polymorphism data. Genetics. 2003;165:2213– 2233.

40. Zhou Y, Song L, Li H. Full-resolution HLA and KIR gene annotations for human genome assemblies. Genome Res. 2024;34:1931–1941.

41. Barker DJ, Maccari G, Georgiou X, Cooper MA, Flicek P, Robinson J, Marsh SGE. The IPD-IMGT/HLA Database. Nucleic Acids Res. 2023;51:D1053–D1060.

42. Abi-Rached L, Gouret P, Yeh J-H, Di Cristofaro J, Pontarotti P, Picard C, Paganini J. Immune diversity sheds light on missing variation in worldwide genetic diversity panels. PLoS One. 2018;13:e0206512.

43. Li H. Protein-to-genome alignment with miniprot. Bioinformatics. 2023;39:btad014.

44. Lees WD, Saha S, Yaari G, Watson CT. Digger: directed annotation of immunoglobulin and T cell receptor V, D, and J gene sequences and assemblies. Bioinformatics. 2024;40:btae144.

