## Supplementary material for "The essential detail: complete haplotype sequences of five human immune regions resolve structure, phase and allelic variation": all supplementary files


---

#### Supplementary figures



- Fig. S1. Residual MHC switches follow identical stretches ..... S2
- Fig. S2. Effect of read depth on the MHC ..... S2
- Fig. S3. Base accuracy of the assembled MHC haplotypes ..... S3
- Fig. S4. MHC allele typing ..... S4



#### Supplementary tables



- Table S2. FCGR structural haplotypes ..... S5
- Table S3. IGHC germline structures and IgG allotype pairings ..... S5
- Table S4. MHC haplotypes at lower read depth ..... S6
- Table S5. Assembly and accuracy of the five regions ..... S6



#### Supplementary methods



1. Samples and read data ..... S7
2. Capture probe sets ..... S8
3. Region definitions ..... S9
4. Read recruitment ..... S10
5. Assembly ..... S10
6. Second-haplotype check and rebuild ..... S11
7. Contig joining and repair ..... S12
8. Contig classification ..... S15
9. Population phasing (MHC) ..... S15
10. HLA block-frequency check ..... S16
11. Gene typing ..... S16
12. Accuracy and phase evaluation ..... S17
13. Read-depth titration ..... S18
14. Settings for the LRC, FCGR, IGHC and TCRB ..... S18
15. FCGR structural analysis ..... S19
16. Haplotype uniqueness analysis ..... S19
17. Software ..... S19
18. Data access ..... S20

Table S1. Read data used for each sample ..... S20



Figures S1-S4, tables S2-S5 and the detailed methods, including table S1, as submitted with the manuscript.

### Additional file 1: supplementary figures

The essential detail: complete haplotype sequences of five human immune regions resolve structure, phase and allelic variation. Chul-Woo Pyo and Daniel E. Geraghty.

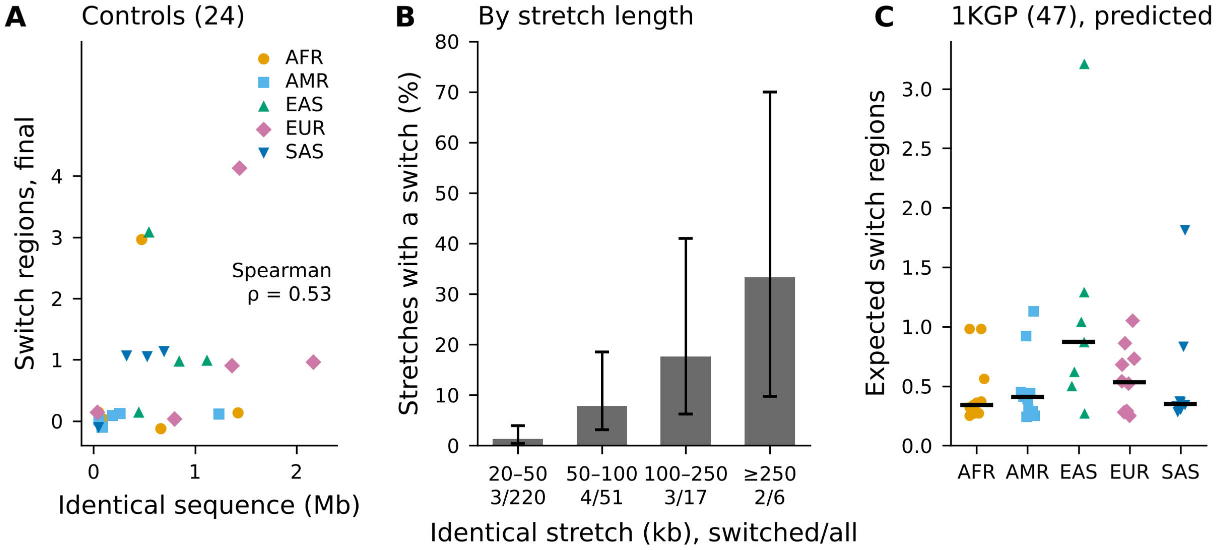



Fig. S1. Residual MHC switches follow identical stretches. a Identical sequence against switch regions in the 24 controls. b Share of identical stretches carrying a switch after phasing, by length. c Expected switches per 1KGP-PacBio sample.

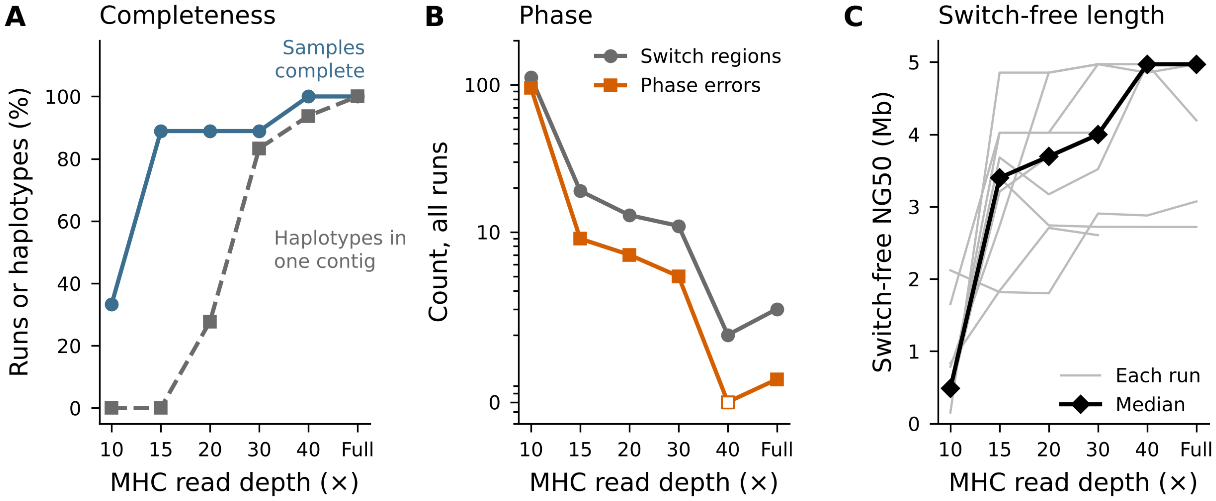



Fig. S2. Effect of read depth on the MHC. Reads of nine controls subsampled to nominal MHC depths, whole workflow rerun. a Completeness. b Switch regions and phase errors (log scale; open marker is zero). c Switch-free NG50 per run and median.

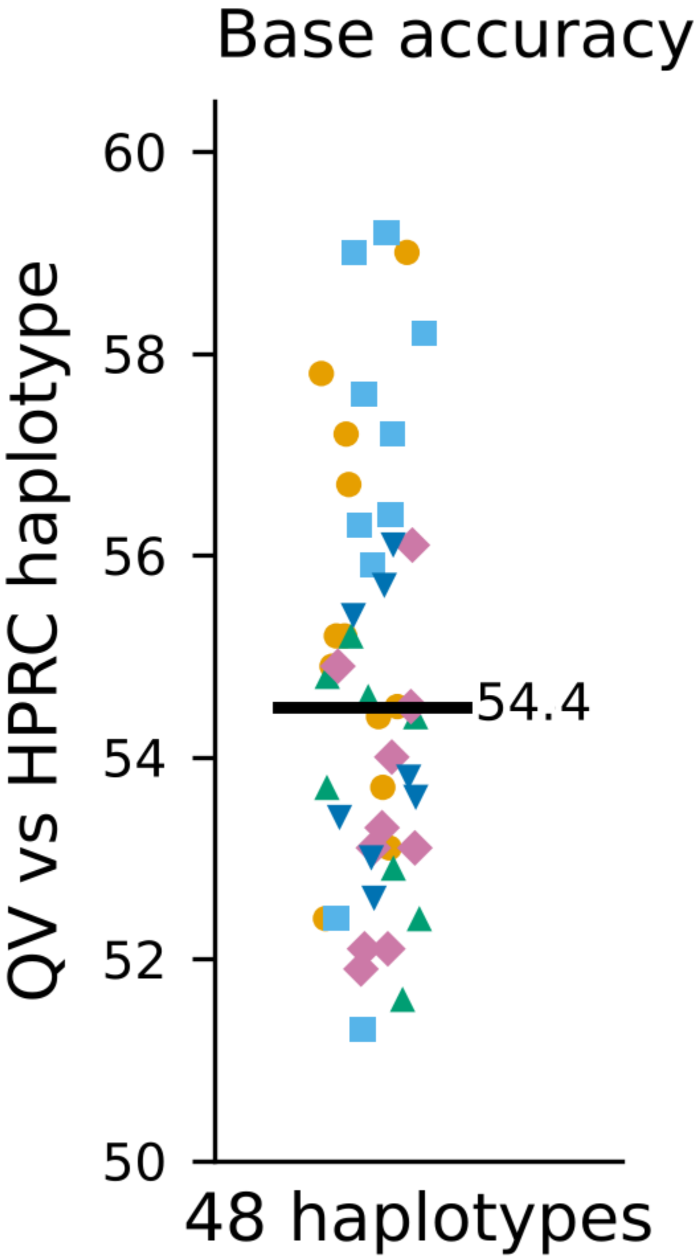


Fig. S3. Base accuracy of the assembled MHC haplotypes. Phred QV of each of the 48 haplotypes of the 24 control samples against the published haplotype it follows, computed from edits in 10-kb windows; the bar is the median (54.4). Marker shape and colour give the sample’s superpopulation. Every value is a lower bound on the true accuracy, because the comparison assembly carries errors of its own.

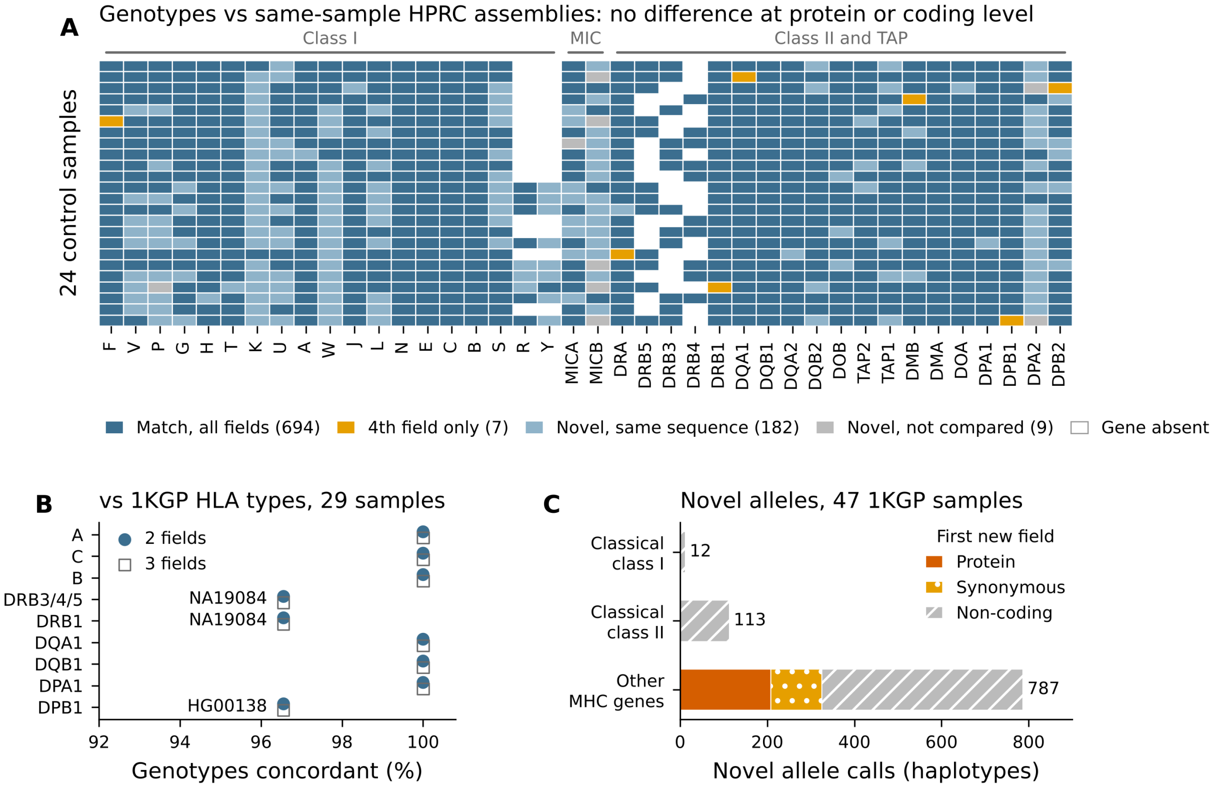


Fig. S4. MHC allele typing. a Genotypes of 40 MHC genes in the 24 controls against the same samples’ published assemblies. No genotype differs at protein or coding level; seven differ only in the non-coding fourth field. b Concordance with published 1000 Genomes HLA types (29 samples) by locus, as first typed; the three differences were false homozygous calls from the hap2 rebuild, corrected before the final calls. c Allele calls with no exact IPD-IMGT/HLA match in the 47 1KGP-PacBio samples, by the first field that is new.

### Additional file 2: supplementary tables

Complete haplotype sequences of five human immune gene regions. Pyo C-W and Geraghty DE.

Table S1, the read data used for each sample, is in additional file 3.

#### Table S2. FCGR structural haplotypes (94 complete 1KGP haplotypes)

| Structure class | Gene order | Haplotypes | Frequency | AFR | AMR | EAS | EUR | SAS |
| --- | --- | --- | --- | --- | --- | --- | --- | --- |
| Reference order | 2A-3A-2C-3B-2B | 76 | 80.9% | 17 | 16 | 10 | 19 | 14 |
| FCGR2C–FCGR3B duplication | 2A-3A-2C-3B-2C-3B-2B | 8 | 8.5% | 1 | 4 | 1 | 1 | 1 |
| FCGR2C–FCGR3B deletion | 2A-3A-2B | 7 | 7.4% | 4 | 2 | 1 | 0 | 0 |
| FCGR3A–FCGR2C duplication | 2A-3A-2C-3A-2C-3B-2B | 2 | 2.1% | 0 | 0 | 2 | 0 | 0 |
| FCGR3A–FCGR2C deletion | 2A-3B-2B | 1 | 1.1% | 0 | 0 | 0 | 0 | 1 |

#### Table S3. IGHC germline structures and IgG allotype pairings (1KGP samples)

| IGHC germline structure | Haplotypes | IGHG3–IGHG1 pairing | Haplotypes |
| --- | --- | --- | --- |
| Canonical (GRCh38) | 51 | G3*11/12 · G1*03 | 19 |
| IGHG4 duplication | 10 | G3*14 · G1*02/15/16 | 13 |
| IGHG4 deletion | 3 | G3*10 · G1*05 | 4 |
| IGHE–IGHA1 block duplication | 2 | G3*21 · G1*08/17 | 3 |
| IGHGP–IGHA1 deletion | 1 | G3*03 · G1*02/15/16 | 3 |
| Incomplete or class-switched | 27 | Other or novel | 24 |

Class-switched haplotypes lost part of the locus in B-lymphoblastoid culture and are excluded from the germline structures. The 51 germline haplotypes with the canonical structure resolved into 48 distinct haplotypes.

#### Table S4. MHC haplotypes at lower read depth (nine controls, reads subsampled, whole workflow rerun)

| Depth | Runs | MHC depth, median | Both haplotypes complete | Switch regions (phase errors) | Switch-free NG50, median |
|---|---|---|---|---|---|
| 10× | 9 | 10.0× | 3/9 | 112 (95) | 0.49 Mb |
| 15× | 9 | 14.9× | 8/9 | 19 (9) | 3.40 Mb |
| 20× | 9 | 19.7× | 8/9 | 13 (7) | 3.70 Mb |
| 30× | 9 | 30.0× | 8/9 | 11 (5) | 4.00 Mb |
| 40× | 8 | 40.1× | 8/8 | 2 (0) | 4.97 Mb |
| Full (cohort) | 9 | 66.5× | 9/9 | 3 (1) | 4.97 Mb |

None of the nine samples carries a DR53 haplotype.

#### Table S5. Assembly and accuracy of the five regions from HiFi reads alone

| Region | Locus | Window | Depth, median | Gap-free, both haplotypes | One contig per haplotype | Median QV | Switches, final |
|---|---|---|---|---|---|---|---|
| MHC | chr6p21 | 4.97 Mb | 41.5× | 69/69 (100%) | 69/69 (100%) | 54.4 | 6 |
| LRC | chr19q13.4 | 1.10 Mb | 36.4× | 62/69 (90%) | 59/69 (86%) | 50.4 | 14 |
| TCRB | chr7q34 | 0.70 Mb | 44.4× | 69/69 (100%) | 69/69 (100%) | 57.3 | 0 |
| FCGR | chr1q23.3 | 0.30 Mb | 56.4× | 68/69 (99%) | 68/69 (99%) | 46.1 | 2 |
| IGHC | chr14q32.33 | 0.35 Mb | 26.2× | 62/69 (90%) | 41/69 (59%) | 46.0 | 11 |

Switches are counted over all control samples against the published assemblies. Switches here are phase errors inside contigs; in the MHC these fall from 16 to 6 through population phasing. The main text counts switch regions, which also include switches across identical stretches and fall from 58 to 17. No other region is population-phased. Of the 44 IGHC haplotypes not in one contig, 39 are class-switched clones of the cell line rather than assembly failures.

### Additional file 3: supplementary methods

The essential detail: complete haplotype sequences of five human immune regions resolve structure, phase and allelic variation. Chul-Woo Pyo and Daniel E. Geraghty.

This document describes every step of the workflow, with the settings used for the final cohort build. Bracketed orange text marks an item that is still open. Genomic coordinates are GRCh38 (Schneider et al. 2017), 1-based and inclusive, unless stated otherwise.

#### 1. Samples and read data

We analysed whole-genome PacBio HiFi reads from 69 individuals: 47 from the 1000 Genomes Project long-read set sequenced on PacBio Revio (1KGP-PacBio) and 22 from the Human Pangenome Reference Consortium (HPRC). By 1000 Genomes superpopulation the cohort comprised 17 AFR, 15 AMR, 14 EUR, 12 SAS and 11 EAS individuals (Table 1). HPRC reads are in SRA under BioProject PRJNA701308 (and PRJNA731524); 1KGP-PacBio reads were taken from the 1000 Genomes Long-Read Sequencing Consortium's public AWS bucket (s3://1000g-ont/1KGP_PacBio_WGS/). Supplementary Table S1 lists the BioSample and run accessions or SMRT cells used for every sample.

##### Selection of 1KGP-PacBio samples

We estimated whole-genome coverage for each of the 138 1KGP-PacBio samples without reading every file: bases per compressed byte were measured on the first 100 MB of each read file and multiplied by the file size, and the total was divided by the genome size. On samples where we also counted all bases, this estimate was within 3 % of the full count. All 45 samples with an estimated coverage of at least 35× were included. To complete the trio of HG01579 we added its parents HG01577 (33.9×) and HG01578 (31.4×). The 47 samples had a median coverage of 38.3× (range 31.4–70.4×). They contain two complete trios (HG04215 with HG03642 and HG03679; HG01579 with HG01577 and HG01578). Two samples (HG01258, HG01530) also have HPRC release 2 assemblies and one (NA20355) an HGSVC3 assembly; these three serve as controls within the 1KGP-PacBio set.

##### Selection of HPRC samples

The 22 HPRC samples were chosen from HPRC release 2 to span the five superpopulations (6 AFR, 4 AMR, 4 EAS, 4 EUR, 4 SAS); to include both KIR A and B haplotypes and every HLA-DR group (DR1/DR8, DR51, DR52, DR53); and to include known difficult cases (HG04157 and HG03804 in the MHC; HG01361, whose KIR haplotypes are nearly identical). Their HPRC assemblies are phased by trio data (16 samples, one of which, NA19240, is also in HGSVC3) or by Hi-C (6 samples, one of which, NA19036, is also in HGSVC3). They were run at full depth (median 65.0×, range 35.0–118.8×). HG01175 was excluded because its read set was contaminated.

In total 25 samples have an independent truth assembly (controls): the 22 HPRC samples plus HG01258 and HG01530 (HPRC) and NA20355 (HGSVC3). QV is measured against HPRC assemblies only, so it is reported for 24 controls.

##### Read files

For each sample we used one read file per SMRT cell. We preferred, in order, the Q20-filtered HiFi FASTQ (dc.q20), the HiFi reads file, and the CCS file, and used a BAM file only when no FASTQ was available. Files from several SMRT cells were processed together as one read set.

#### 2. Capture probe sets

Reads from each region were recruited with region-specific sets of 80-nt probes (Table 2). Each set consists of a base set and fill probes added to close stretches with no probes (version 2, used for the final cohort).

##### MHC base set

The MHC base set started from 2,014 probes tiled about one per 5 kb across GRCh38 chr6:28,510,020–33,480,577 and the eight GRCh38 MHC ALT haplotypes, skipping repeat-masked sequence. To these we added 3,912 80-mers derived from 120-nt probes covering the HLA and MIC genes. Every probe was then screened against GRCh38.p14: a probe was removed if it had an exact 70-mer match or a BLAST+ (Camacho et al. 2009) hit of at least 70 bp at ≥ 95 % identity outside the MHC window and the ALT haplotypes. This removed 205 probes, leaving 5,721.

##### Base sets for the other regions

The base sets for the other four regions are 80-nt capture-probe panels ("RecA" panels) *[state who designed these panels and how, or cite them]*: LRC 566 probes (182 for the non-KIR part of the LRC and 384 for KIR, of which 354 are allele-rescue probes drawn from several KIR reference haplotypes and 30 a GRCh38 backbone), FCGR 116 (including probes in the FCGR1A, FCGR1BP and FCGR1CP loci), IGHC 242 and TCRB 316. They went through the same GRCh38.p14 specificity screen as the MHC set (2026-10-13). For each region the allowed space was the region window plus that region's own GRCh38 ALT and patch contigs (50 for LRC/KIR, one each for IGHC and TCRB) and, for FCGR, the three FCGR1 loci. The screen removed 2 LRC, 6 FCGR, 7 IGHC and 23 TCRB probes, leaving 564, 110, 235 and 293. Of the 110 FCGR probes, 92 lie in the low-affinity FCGR cluster and 18 in the FCGR1 loci.

##### Fill probes (version 2)

Fill probes were designed from the HPRC release 2 region assemblies. Samples were split 75 %/25 % into a design set and a held-out set. In each design haplotype we found stretches longer than 5 kb with no base-set probe and took candidate 80-mers every 150 bp inside them. A candidate was kept if it contained only A, C, G and T, had a GC content of 25–75 %, no homopolymer of 8 or more and a DUST (Morgulis et al. 2006) score of at most 2, and was no more than 25 % soft-masked. Specificity was checked against both GRCh38 and T2T-CHM13 v2.0 (Nurk et al. 2022): a candidate was dropped if any of its 32-mers occurs more than 20 times in either genome, if it matches any place outside the region ±100 kb with at most one mismatch, or if it cannot be placed in either genome. From the remaining candidates, probes were chosen greedily to minimise the total probe-free length beyond 4 kb (the sum over gaps of $\max(0, \text{gap} - 4\text{ kb})$). Coverage of the held-out haplotypes was used to check the design.

Because HLA-DR53 haplotypes (DRB4–DRB1) are absent from GRCh38 and its ALT haplotypes, this stretch had a probe-free gap of about 32–35 kb in DR53 haplotypes. We designed a further 495 probes from the DRB4–DRB1 sequence of 208 HPRC DR53 haplotypes, using the same filters and requiring their

32-mers to be unique outside chr6:27.5–34.5 Mb in both GRCh38 and CHM13. This reduced the longest probe-free stretch in DR53 haplotypes to about 6 kb.

The DRB4–DRB1 probes were added after the cohort's read sets had been scanned. They were used for four samples only (HG01068, HG01517, HG02661 and NA19077): their reads were scanned again with these 495 probes alone, and the new MHC reads were added before the MHC was reassembled. The other 65 samples were recruited without them.

**Table 2. Probe sets and recruitment settings.**

| Region | Base probes | Fill probes | Total (v2) | Probe match (region pass) | Confirmation (aligned length, query covered, identity) |
| --- | --- | --- | --- | --- | --- |
| MHC | 5,721 | 1,465 + 495 DRB4–DRB1 | 7,681 | k = 70, 1 mismatch, middle base masked | ≥ 2 kb, ≥ 50 %, ≥ 90 % |
| LRC | 564 | 355 | 919 | k = 80, exact, no N | ≥ 2 kb, ≥ 50 %, ≥ 90 % |
| FCGR | 110 | 50 | 160 | k = 80, exact, no N | ≥ 1 kb, ≥ 30 %, ≥ 85 % |
| IGHC | 235 | 140 | 375 | k = 80, exact, no N | ≥ 1 kb, ≥ 30 %, ≥ 85 % |
| TCRB | 293 | 158 | 451 | k = 80, exact, no N | ≥ 1 kb, ≥ 30 %, ≥ 85 % |

### 3. Region definitions

Each region has an analysis window, used for read recruitment checks, assembly evaluation and population phasing, and a key-gene span, used to score contiguity. The key-gene span runs from the first to the last key gene along GRCh38, with 5 kb added on each side (Table 3). A key gene counts as placed when it aligns to GRCh38 inside the window. In IGHC, analyses use the first 307 kb of the window (to chr14:105,857,000), which holds all constant genes and excludes the variable-gene part of the locus.

**Table 3. Region windows and key-gene spans (GRCh38).**

| Region | Analysis window | Key-gene span (±5 kb) | Key genes |
| --- | --- | --- | --- |
| MHC | chr6:28,510,120–33,480,577 (4.97 Mb) | chr6:29,725,983–33,125,785 (3.40 Mb) | 44 placed genes, HLA-F … HLA-DPB2 |
| LRC (KIR/LILR) | chr19:54,000,000–55,100,000 (1.10 Mb) | chr19:54,215,030–55,050,994 (0.84 Mb) | 32 genes, LILRB3 … GP6 |
| FCGR | chr1:161,450,001–161,750,000 (300 kb) | chr1:161,509,753–161,715,785 (206 kb) | 6 genes, FCGR2A … FCRLA |
| IGHC | chr14:105,550,001–105,900,000 (350 kb); analysed to 105,857,000 (307 kb) | chr14:105,581,087–105,858,900 (278 kb) | 11 constant genes, IGHA2 … IGHM |
| TCRB | chr7:142,200,000–142,900,000 (700 kb) | chr7:142,294,239–142,818,044 (524 kb) | 55 placed genes, TRBV1 … TRBV30 |

##### MHC subregions and phasing blocks

MHC subregions were anchored on genes (coordinates 1-based): extended class I chr6:28,510,120–29,602,237 (to GABBR1); class I 29,602,238–31,511,124 (GABBR1 to MICB); class III 31,511,125–32,224,067 (MICB to NOTCH4); class II 32,224,068–33,129,113 (NOTCH4 to HLA-DPB2); extended class II 33,129,114–33,480,577. For phasing statistics the MHC was divided at the midpoints between neighbouring genes into three blocks: class I chr6:28,510,120–31,520,042 (GPX6 to MICB), class III 31,520,043–32,382,620 (MCCD1 to TSBP1) and class II 32,382,621–33,480,577 (BTNL2 to ZBTB9).

##### LRC blocks

The LRC contains two variable-number tandem repeats, at about 133 kb and 408 kb from the window start, that no read spans in most samples. Phasing was therefore reported in three blocks: B1, 0–133.75 kb; B2, 134.45–408.45 kb; and B3, 408.85–1,100 kb (offsets from chr19:54,000,000). B3 holds the LENG8 to GP6 stretch, including the KIR genes; its phasing was scored on 448.5–1,039 kb.

#### 4. Read recruitment

Recruitment was done in three steps.

- Combined scan. All reads of a sample were scanned once with BBDuk (Bushnell 2014) against the union of the five version-2 probe sets (k = 70, one mismatch allowed, both strands). This pass is permissive and only reduces the whole-genome read set to a small pool.
- Region pass. The pool was scanned again with each region's own probes (Table 2): the MHC with k = 70, one mismatch and the middle base masked; the other regions with k = 80, exact matches only, and no k-mers containing N. Because BBDuk can report a long k-mer match assembled from pieces of different overlapping probes, every matched read was then checked against the single probes: it was kept only if it contains one window of k bases from one probe (MHC: 70 bp with at most one mismatch; other regions: an exact 80 bp). Reads shorter than 5,000 bp were discarded (in both the combined and the region pass). The reads kept here ("probe-matched reads") are the input to assembly.
- Confirmation. Probe-matched reads were aligned with minimap2 (Li 2018) to the region's reference (the GRCh38 window; for the MHC also the eight ALT haplotypes, and for FCGR also the FCGR1A, FCGR1BP and FCGR1CP loci). A read was confirmed when its primary alignment had at least 2 kb aligned covering at least 50 % of the read at ≥ 90 % identity (MHC and LRC), or at least 1 kb, 30 % and 85 % (FCGR, IGHC, TCRB); no mapping-quality filter was applied. Confirmed reads are used to measure region depth and for quality control; they were not used to restrict the assembly input.

We assembled the probe-matched reads rather than the confirmed reads because the confirmation step depends on similarity to GRCh38 and would discard reads from sequence that is absent from or very divergent to the reference (for example DR53 haplotypes or KIR gene-content variants). Off-target contigs that result are removed after assembly (section 8). Contigs from the FCGR1 loci, which the FCGR probes also capture, are removed there as off-target.

#### 5. Assembly

Each region was assembled separately with hifiasm 0.25.0-r726 (Cheng et al. 2021) in haplotype-resolved mode without parental or Hi-C data, giving two haplotype assemblies (hap1 and hap2) per sample and region. All runs used -f0 (no initial k-mer filtering, suitable for small inputs), -l 1 (light purging of haplotype duplications) and -i (ignore saved overlap files). Region-specific settings are in Table 4. For FCGR and IGHC, which contain long segmental duplications, the expected homozygous coverage (--hom-cov) was set for each sample to the measured region depth: probe-matched read bases divided by (window length + mean read length); it was not set for the allele-binned hap2 assembly (section 6), whose reads are not at two-haplotype depth. The same hifiasm version and settings were used for all 345 sample-region assemblies.

**Table 4. hifiasm settings (all runs: -f0 -l 1 -i).**

| Region | Settings | --hom-cov set per sample |
| --- | --- | --- |
| MHC | -s 0.40 -D 10 -N 100 --max-kocc 2000 | – |
| LRC | -s 0.95 -D 20 -N 200 --max-kocc 5000 | – |
| FCGR | default -s; -D 20 -N 200 --max-kocc 5000 | yes |
| IGHC | -s 0.95 -D 20 -N 200 --max-kocc 5000 | yes |
| TCRB | -s 0.95 -D 20 -N 200 --max-kocc 5000 | – |

### 6. Second-haplotype check and rebuild

With low-depth, region-only input, hifiasm sometimes returns a second haplotype that is a near copy of the first, or a fragmented one. We kept hifiasm's hap2 when all of the following held:

- its total length was at least 0.8 × that of hap1;
- it differed from hap1 at a rate of at least $1 \times 10^{-4}$ per aligned base;
- it had at most two more contigs of ≥ 50 kb than hap1; and
- its contig N50 was at least 0.5 × that of hap1.

Otherwise hap2 was rebuilt by binning reads by allele:

- A single-copy hap1 was made first. Hap1 contigs whose reference span was already at least 80 % covered by other hap1 contigs were set aside, stretches of ≥ 20 kb covered twice were cut out, and pieces of ≥ 10 kb were kept.
- Reads were aligned to this hap1 and heterozygous sites were called where depth was ≥ 10 and ≤ 1.3 × the median, the minor allele had ≥ 3 reads and a fraction of 0.35–0.65, and base quality was ≥ 20.
- Each read voted at the sites it covers. Reads with ≥ 70 % of votes for the hap1 allele went to the hap1 bin and reads with ≥ 70 % for the other allele to the hap2 bin. Reads covering no informative site went to both bins, and reads not aligned to hap1 to the hap2 bin.
- The hap2 bin was assembled with hifiasm with purging switched off (-l 0).
- A set-aside hap1 piece that was found in the new hap2 (≥ 99.8 % identity over ≥ 90 % of its length) stayed out of hap1; otherwise it was returned to hap1.
- If the rebuilt hap2 was itself a near copy of hap1 (fewer than $5 \times 10^{-5}$ differences per base) while hifiasm's hap2 was not, and hifiasm's hap2 was at least half the length of hap1, hifiasm's hap2 was kept.

##### Moving a duplicated full-length contig (FCGR and IGHC)

In FCGR and IGHC, after the second-haplotype step, each haplotype was checked for contigs that on their own cover at least 60 % of the region window. If one haplotype had two or more such contigs and the other had none, the best one (by identity, then coverage, then length) stayed and the next best was moved to the other haplotype. If both haplotypes had two, the pairing of the second contigs was chosen after gene annotation to minimise genes covered twice on a haplotype. In the cohort this moved one contig (NA19240 IGHC, from hap1 to hap2); the two-and-two case did not occur.

##### Read-supported switch correction

hifiasm can switch from one haplotype to the other within a contig. We detected such switches from reads. Heterozygous SNVs were taken from alignments (minimap2 asm5) of hap2 to hap1 longer than 10 kb, and reads were aligned to hap1 (mapping quality ≥ 20). At each point between heterozygous sites, reads covering the five sites on each side were counted as cis (the same haplotype on both sides) or trans. A switch was called when at least three reads were trans, trans reads were ≥ 70 % of the spanning reads, at most one read was cis, and the point lay at least 30 kb from the ends of both the hap1 and hap2 contigs. The correction exchanged the contig tails beyond the switch between hap1 and hap2. On 87 HPRC trio samples, used only to set these thresholds, the corrections were right in 74 and wrong in 11 cases in the MHC, 18/0 in the LRC and 14/0 in TCRB. The correction was applied in the MHC, LRC and TCRB. In FCGR and IGHC switches were reported but not corrected: in IGHC the reads of B-lymphoblastoid cell lines include clonal rearrangements that mimic switches.

#### 7. Contig joining and repair

After assembly, contigs on each haplotype were joined or repaired by the operations below. Each operation was logged with its read evidence. Unless stated otherwise, an operation was accepted only when at least three reads aligned through each new junction at ≥ 99 % identity. Table 5 shows which operations were active in each region.

##### Filling stretches that hifiasm built once

When two contig ends of one haplotype faced each other on a single contig of the other haplotype, the stretch between them was a candidate. It was filled with the other haplotype's sequence when the reads showed that the stretch is present on both haplotypes (depth on the other haplotype at least 1.6 × its median) and 10 kb next to each break matched the other haplotype at ≥ 99.9 % identity. A fill restores sequence, not phase: no read links the two sides of a collapsed stretch, so the pairing of the flanks is hifiasm's.

##### Read test for fills below the depth threshold

A candidate that failed the 1.6 × depth test was still filled when the reads, aligned to the other haplotype alone, showed the stretch on both haplotypes: no read crossing the stretch skipped it, and either at least three reads ran straight through it or, for stretches longer than the reads, its depth was at least 0.75 × that of its flanks. Stretches below 0.6 × the flank depth were never filled.

##### Overlap merge

Two contigs of one haplotype were merged when their facing ends overlapped by at least 5 kb at ≥ 99.9 % identity, placed on GRCh38 with the same overlap (within 2 kb), the depth over the overlap was no more than 1.5 × that of the flanks (so it is one copy, not a collapsed tandem duplicate), and at least three reads ran through both ends of the overlap. An end extending up to 10 kb past the overlap was trimmed when at most two reads ran into it; otherwise the contigs were not merged.

##### Local reassembly

A gap that the other haplotype could not bridge, because the flanks differ between haplotypes, was bridged by a local hifiasm assembly of this haplotype's reads at the break. The bridge was kept only if the local contig carried both flanks at ≥ 99.9 % identity, at least three reads spanned each join, and at least three reads ran straight through the new sequence with none skipping it. Bridges longer than 15 kb, which no read spans, were judged on read depth instead.

##### Homozygous end extension

A contig end with no partner contig, whose last 50 kb matched the other haplotype at ≥ 99.9 % identity while the other haplotype continued at least 10 kb further, was extended with the other haplotype's sequence. This required at least three reads to cross the end straight (at most 20 % of reads clipped there) and the depth past the end to be at least 0.75 × the depth before it; a haplotype that lacked the extension would halve it.

##### Rescue of alleles lost by the rebuild

Where a rebuilt hap2 (section 6) had copied hap1 at a locus whose other allele was present in hifiasm's own hap2 or in the contigs assembled from the hap2 bin, that allele replaced hap2's sequence when at least 5 reads and ≥ 20 % of reads carried it, at most one read carried hap2's base, and hap1's allele was itself supported by at least 5 reads and ≥ 20 %.

##### Joins without read support

Two kinds of joins were made for contiguity only and are not supported by reads. In the MHC, an AT-rich tandem repeat at chr6:28.71 Mb could not be crossed by reads in most samples; the two sides were joined with a run of N that sizes the repeat to its median length in 458 HPRC haplotypes (2,781 bp; range 2.2–7.4 kb). Where one read crossed the repeat, its bases replaced the N run (four haplotypes, listed in Table 6); two MHC haplotypes keep an N run. In the LRC, the repeats at about 133 kb and 408 kb were joined with N runs sized to the panel median gap (657 bp and 2,446 bp beyond the reference length), keeping hifiasm's pairing of the flanks. In the controls hifiasm's pairing agreed with the HPRC assembly at 73 % (133 kb repeat) and 63 % (408 kb repeat) of haplotypes, so the phase across these repeats is uncertain, and phasing statistics are reported per block. In the final build, 90 of 138 LRC haplotypes contain at least one such N join.

**Table 5. Joining and repair operations by region.**

| Operation | MHC | LRC | FCGR | IGHC | TCRB |
| --- | --- | --- | --- | --- | --- |
| Fill of stretch built once | yes | yes | yes | yes | yes |
| Read test, overlap merge, local reassembly, end extension | yes | yes (not at the two repeats) | yes | no[1] | yes |
| Allele rescue in rebuilt hap2 | yes | yes | yes | yes | yes |
| N join without read | AT repeat | 133/408 kb | – | – | – |

| | | | | | |
|---|---|---|---|---|---|
| support | | repeats | | | |
| Read-supported switch correction | applied | applied | report only | report only | applied |

[1] In IGHC the reads from B-lymphoblastoid cell lines mix germline and clonally switched haplotypes, so these operations would join unrelated molecules; they were allowed only for the three haplotypes listed in Table 6.

##### Sample-specific corrections

Where the automatic operations could not resolve a problem found in review, a correction was made for that sample only (Table 6). Each correction is recorded in a configuration file with its read evidence and is re-applied when the workflow is rerun.

**Table 6. Sample-specific corrections.**

| Region | Sample / haplotype | Correction |
|---|---|---|
| MHC | NA20525 hap1 | Gap filled from a single read spanning it (the only read evidence) |
| MHC | HG00555 | A duplicated contig start replaced by the matching hap2 sequence |
| MHC | HG01880, NA20525 | A misassigned contig moved to the other haplotype |
| MHC | HG06807 | Contig tails exchanged between haplotypes at an identical stretch |
| MHC | NA19240; HG00555 hap2; NA20775 hap1 and hap2 | AT-repeat gap at chr6:28.71 Mb: left side exchanged (NA19240) and/or gap filled from reads |
| LRC | HG01993 hap2 | hifiasm's own sequence restored over a stretch where the rebuilt hap2 lost 4 KIR variants |
| LRC | NA20811 hap2 | Two contigs joined at a read-supported overlap |
| LRC | HG04215 hap2 | Two contigs joined along the hifiasm unitig path |
| LRC | HG02602 hap2 | A duplicated contig removed and 131,850 bp of overlapping end trimmed |
| LRC | HG01443 hap1 | Contig end extended along the homozygous hap2 sequence |
| TCRB | HG01937 hap2 | Contig extended along the hifiasm unitig path |
| FCGR | HG00138 hap2 | Contig extended along the hifiasm unitig path |
| IGHC | HG01891, HG01123, HG01916 hap1 | Contig extended along the hifiasm unitig path |
| IGHC | HG00232 hap2; HG01937 hap1 | Overlap merge allowed for this haplotype only |
| IGHC | NA18952 hap1 | Homozygous end extension allowed for this haplotype only |
| LRC (typing) | HG06807 hap1 | KIR3DL3 call accepted after sequence review |

### 8. Contig classification

Each contig was aligned to the region's GRCh38 reference and classified per haplotype, taking contigs in order of decreasing reference span:

• target: adds at least 10 kb of reference not already covered by a larger target contig of the same haplotype;

• contained: aligns to the region but lies inside the span of larger target contigs. A contained contig that is ≥ 90 % covered at ≥ 99.9 % identity by a target of either haplotype is a duplicate and is removed; other contained contigs (possible extra gene copies or alternate alleles) are reported but not used for typing. A copy of the other haplotype placed where a larger target already has sequence is also treated as a duplicate;

• unplaced: less than 50 % of its length aligns to the region. Unplaced contigs were mapped to the whole of GRCh38.p14 (primary and ALT): those mapping within 1 Mb of the region or to its ALT haplotypes are divergent region sequence (for example DR52/DR53 DRB genes or KIR B haplotype genes) and are kept; the rest are off-target and removed.

Target and divergent contigs form the final haplotype used for typing and evaluation. Breaks are gaps between consecutive target contigs along GRCh38.

### 9. Population phasing (MHC)

Population phasing was applied in the MHC only; for the LRC, FCGR and TCRB the same scores were computed and reported but not applied; IGHC was not scored.

**Panel**

The panel was built from the MHC assemblies of HPRC release 2 (231 samples; Lucas et al. 2026) and of 61 HGSVC3 samples not in HPRC (Logsdon et al. 2025): 584 haplotypes from 292 samples, of which 583 cover the MHC window completely. Each haplotype was converted to a set of SNVs and indels against the GRCh38 window. For each sample, all members of its 1000 Genomes family (1000 Genomes Project Consortium 2015; Byrska-Bishop et al. 2022) were removed from the panel.

**Junctions**

A junction was a stretch of at least 10 kb in which hap1 and hap2 are identical, inside sequence covered by both haplotypes and not touching a contig end; identical stretches separated by fewer than three differences were merged. Junctions less than 10 kb apart were decided together as a cluster (clusters of more than 12 junctions were split). The final cohort had 1,138 junctions.

**Step 1, local scoring**

For each cluster, every combination of keeping or swapping its junctions was scored over the flanks (up to 50 kb each side, bounded by the next junction and requiring at least three differences) and the islands between its stretches. For each combination the score was $\log10 \, \Sigma \exp(-d/\tau)$ summed over panel haplotypes and our two haplotypes, with $d = \text{SNVs} + 0.5 \times \text{indels}$ between our sequence and the panel haplotype, and $\tau = 0.1$. The best combination was applied if it beat keeping all junctions by at least 3 (log10).

##### Step 2, whole-MHC refinement

Each haplotype was then modelled as a mosaic of panel haplotypes across the 4.97-Mb window with a Li–Stephens copying model (Li and Stephens 2003). Markers were the sites at which hap1 and hap2 differ inside jointly covered sequence. The probability of switching template between markers $d$ bp apart was $1 - \exp(-d / 3\ \text{Mb})$, the mismatch probability was 0.03, and a panel haplotype not covering a marker contributed 0.5. Starting from step 1, a greedy search considered flipping everything to the right of one junction, or a block spanning up to three junctions, and applied the best move while it improved log10 P(hap1) P(hap2) by at least 1 (at most 60 rounds).

##### Applying a swap

A swap cut both contigs at a 40-mer shared by hap1 and hap2 inside the identical stretch and exchanged the right-hand parts, so no bases were lost or duplicated.

##### Confidence

A decision was called confident when its panel support was at least 3 (log10) and the refinement agreed with it.

##### Choice of settings and independence of the test set

The cluster threshold and the gap between clustered junctions (step 1) and the refinement settings (step 2) were chosen on 72 HPRC trio samples and tested on 25 test samples. The two sets share no sample and no 1000 Genomes family; three test samples (HG01123, HG02486, HG06807) and two training samples (HG005, HG02559) are not in the 1000 Genomes pedigree, and no HPRC parent of a test sample is in the training set. The flank length, $\tau$ and indel weight were set earlier, in a grid search on 110 samples that included 20 of the 25 test samples, so test results for these three settings may be slightly optimistic. They were not changed after the train/test split was made.

#### 10. HLA block-frequency check

For neighbouring HLA blocks (A; C–B; DRB3/4/5–DRB1–DQA1–DQB1; DPA1–DPB1) we computed log10 LR = log10[f(L1R1) f(L2R2) / f(L1R2) f(L2R1)], where f is the EM-estimated (Excoffier and Slatkin 1995) haplotype frequency in the sample's superpopulation from 1000 Genomes HLA types (2,486 samples; Abi-Rached et al. 2018). The sample's family was excluded, and frequencies were shrunk toward the product of the block frequencies ($\lambda = 1$). Scores of $\leq -1$ were flagged for review of the reads and were never applied automatically.

#### 11. Gene typing

##### HLA and KIR

The typing contigs of each haplotype (MHC from the population-phased copy) were annotated with Immuannot (Zhou et al. 2024; commit 31362c3, 13 March 2025) against IPD-IMGT/HLA 3.59.0 and IPD-KIR 2.13.0 (Barker et al. 2023; Robinson et al. 2013) and compared with the HPRC release 2 Immuannot calls, which use the same database releases (Zhou and Li 2025). HLA alleles were compared at three fields and KIR alleles at five digits. A genotype was concordant when both alleles agreed, with a gene absent from a haplotype counted as an allele. A novel allele without a name was compared by sequence: our call matched an HPRC "new" allele when our gene sequence occurs exactly in the HPRC haplotype; otherwise the genotype was not compared at that resolution. HFE and C4 were not compared. A sample was flagged for review when its two haplotypes carried the same KIR call at ≥ 80 % of their KIR genes. External HLA typing was taken from 1000 Genomes HLA types (Abi-Rached et al. 2018).

##### FCGR

FCGR gene copies were found by aligning the precursor protein sequences (UniProt Consortium 2023) of FCGR2A (UniProt P12318), FCGR2B (P31994), FCGR2C (P31995), FCGR3A (P08637) and FCGR3B (O75015) to each haplotype with miniprot 0.18 (Li 2023). Functional variants were read from the aligned protein: FCGR2A H131R and Q27W/R; FCGR2B I232T; FCGR2C Q57X (stop); FCGR3A F158V and L48H/R; and the FCGR3B HNA-1a/b/c allotypes. The FCGR2B promoter variants −386 and −120 and the FCGR2C splice site c.798+1 were called by locating the GRCh38 sequence 25 bp on each side (at most 4 mismatches) and reading the base between.

##### IGHC and TCRB

IG and TR variable, diversity and joining genes were annotated with Digger 0.9 (receptor-utils 0.0.69; Lees et al. 2024) using the IMGT reference sets (Lefranc et al. 2015). IGHC constant genes were located by BLAST of their exons; IGHG allotypes were called from the CH1–CH3 exons.

#### 12. Accuracy and phase evaluation

##### Base accuracy (QV)

Our contigs were cut into 10-kb windows and each window was aligned (minimap2 asm5) to both HPRC haplotypes of the same sample. A window was informative when at least 8 kb aligned and one HPRC haplotype was closer than the other by at least two edits, or when it aligned to one HPRC haplotype only; windows that were equally close to both (ties) or did not align were excluded. Edits were counted as SNVs plus indel events (each indel counted once, regardless of length). For each of our haplotypes, $QV = -10 \log10(E / B)$, where $E$ is the total edits and $B$ the total aligned bases in its informative windows against the closer HPRC haplotype, with $E$ set to 0.5 when no edit was found. QV is reported as the median and range over haplotypes. No other masks were applied.

##### Phase

A switch was a change in which truth haplotype our haplotype followed, using the same 10-kb windows. Mirror switches on the two haplotypes counted as one switch region. A switch pinned to ≤ 10 kb in heterozygous sequence was a phase error; one across an identical stretch of ≥ 20 kb was a switch across an identical stretch. Segment switches were counted between consecutive informative 10-kb segments. Switch-free NG50 cut contigs at every switch region and took the length $L$ at which pieces $\geq L$ cover half of the window (4.97 Mb for the MHC), reporting the smaller of the two haplotypes.

##### Trios

For trios, a child site was informative when one parent alone carried the allele and both parental haplotypes were assembled there; parent-of-origin blocks needed at least five consecutive informative sites.

##### Expected phase in samples without truth

For samples without truth, a risk model assigned each identical stretch the switch rate observed in the controls for its length (20–50 kb, 1 %; 50–100 kb, 8 %; 100–250 kb, 18 %; ≥ 250 kb, 33 %), plus phase errors at 0.049 per Mb of heterozygous sequence. Expected switches, the probability of a switch-free MHC and the predicted NG50 came from 2,000 simulations. Classical HLA genes were split into phase blocks wherever the stretches between two genes carried a switch risk of at least 5 %.

#### 13. Read-depth titration

Reads of nine controls were subsampled by a hash of the read name, so that lower depths are subsets of higher ones, to nominal 10×, 15×, 20×, 30× and 40× MHC depth (40× for eight controls; HG01258 has 38× in total). The whole workflow was rerun with the current rules and without sample-specific corrections. Subsampled runs were not HLA-typed. Results are counts, medians and ranges; intervals on proportions are 95 % Wilson intervals (Wilson 1927).

#### 14. Settings for the LRC, FCGR, IGHC and TCRB

The LRC, FCGR, IGHC and TCRB were processed with the same workflow as the MHC. The differences are summarised in Table 7: probes and recruitment (Table 2), hifiasm settings (Table 4), joining operations (Table 5) and population phasing. IGHC was not scored against the panel. In the LRC, FCGR and TCRB junctions were defined as in the MHC (identical stretches ≥ 10 kb) and each junction was scored on its own (without clustering or refinement) and a swap was flagged when the panel supported it by ≥ 2 (stretches of 10–20 kb) or ≥ 1.5 (≥ 20 kb) (log10). These calls were reported, not applied.

**Table 7. Region-specific settings and benchmarks.**

| Region | Population panel (haplotypes) | Population phasing | Benchmarks |
| --- | --- | --- | --- |
| MHC | 584 (292 samples) | applied (clusters + refinement) | HPRC/HGSVC3 controls (25); 2 trios; HLA typing vs 1000 Genomes and HPRC |
| LRC | 584 | reported only; per block B1–B3 | HPRC/HGSVC3 controls; 2 trios; KIR typing vs HPRC release 2 calls |
| FCGR | 584 | reported only | HPRC/HGSVC3 controls typed the same way (copies, variants, gene sequence); 2 trios |
| IGHC | – | not scored | HPRC/HGSVC3 controls; 2 trios; constant-gene and IGHG allotype calls vs HPRC |
| TCRB | 584 | reported only | HPRC/HGSVC3 controls; 2 trios; TRBV/D/J calls vs HPRC |

### 15. FCGR structural analysis

Gene copies were found by protein alignment (section 11): overlapping miniprot hits form one copy, named after the protein with the best alignment score, because the paralogs differ by only a few residues. Copies were ordered along each contig, oriented by the contig's placement on GRCh38. The ordered list of copies is the haplotype's structure (GRCh38: FCGR2A–FCGR3A–FCGR2C–FCGR3B–FCGR2B). A haplotype was called complete when it had no break between the start of FCGR2A and the end of FCGR2B; only complete haplotypes were assigned a structure. Structures were grouped into classes by copy number: reference order (one copy of each); FCGR2C–FCGR3B deletion or duplication; FCGR3A deletion; FCGR3A–FCGR2C deletion or duplication; FCGR3A duplication; an FCGR3A-like copy at the FCGR3B position; and other. As an independent check of copy number, the GRCh38 gene sequences were aligned to every haplotype with minimap2 (asm20; ≥ 90 % of the gene at ≥ 95 % identity).

Functional variants were read on each copy and so are phased by the contig that carries them. FCGR2C was classed as stop, classical open reading frame or non-classical open reading frame from Q57X and c.798+1A>G (Nagelkerke et al. 2019), and every FCGR2B and FCGR2C copy received a promoter haplotype (2B.1–2B.4) from −386G>C and −120T>A. Structure frequencies were reported for the 47 1KGP-PacBio samples. For validation, the HPRC haplotypes of the controls were typed in the same way and compared by structure, functional variant on the same copy and exact gene sequence; the two trios were checked for Mendelian consistency of the child's haplotypes with the parents' assembled haplotypes. FCGR switches were not corrected (section 6), so phasing between distant copies relies on contiguity.

### 16. Haplotype uniqueness analysis

A full haplotype was defined as the ordered string of the region's gene calls on one assembled haplotype: all 40 MHC genes at two-field resolution (Supplementary Table 15 of the MHC report), the centromeric and telomeric KIR allele halves, the TRBV/D/J allele string, and the seven IGHC constant-gene calls. For FCGR, where the usual marker is a diploid genotype, the unit was one person's diploid profile: structure class, gene copy numbers and every functional variant. Haplotypes were then grouped by the usual marker value (classical HLA allele, KIR gene-content motif, TCRB structure, IgG allotype, FCGR3A genotype) and the number of distinct full haplotypes within each group was counted. Counts are of observed distinct values, not estimates of diversity, and are bounded by the cohort size.

### 17. Software

**Table 8. Software and database versions.**

| Tool | Version | Use |
| --- | --- | --- |
| BBDuk (BBTools) | 39.81 | Probe-based read recruitment (Bushnell 2014) |
| pyahocorasick | 2.3.1 | Single-probe check of BBDuk matches |
| minimap2 | 2.30 (workflow); 2.28 (Immuannot environment) | Read and contig alignment (Li 2018) |
| hifiasm | 0.25.0-r726 | Assembly (Cheng et al. 2021) |
| samtools | 1.23.1 (workflow); 1.25 (typing | Alignment files, depth, pileups (Danecek |

| | | |
|---|---|---|
| | environment) | et al. 2021) |
| pysam | 0.23.3 | Alignment parsing |
| BLAST+ | 2.16.0 and 2.17.0 | Probe specificity, IGHC exon search (Camacho et al. 2009) |
| Immuannot | commit 31362c3 (2025-03-13) | HLA and KIR annotation (Zhou et al. 2024) |
| IPD-IMGT/HLA; IPD-KIR | 3.59.0; 2.13.0 | Allele databases (Barker et al. 2023; Robinson et al. 2013) |
| miniprot | 0.18 | FCGR protein-to-contig alignment (Li 2023) |
| Digger (receptor-digger); receptor-utils | 0.9.0; 0.0.69 | IG/TR V, D, J annotation (Lees et al. 2024) |

Conda environment lock files and all workflow scripts are provided with the code; the repository URL, release tag and archive DOI will be added on release.

#### 18. Data access

HiFi reads: HPRC, SRA BioProject PRJNA701308 (and PRJNA731524); 1KGP-PacBio, s3://1000g-ont/1KGP_PacBio_WGS/ (1000 Genomes Long-Read Sequencing Consortium). Per-sample accessions are in Supplementary Table S1. Truth and panel assemblies: HPRC release 2 (assembly index assemblies_release2_v1.0; Lucas et al. 2026) and HGSVC3 (GenBank accessions as in Logsdon et al. 2025). HLA and KIR calls of HPRC release 2: Zenodo 15285071. 1000 Genomes HLA types: Abi-Rached et al. 2018. Assembled haplotypes, typing results and code: deposited at Zenodo; the DOI will be added on deposit.

**Supplementary Table S1. Read data used for each sample.**

| Sample | Source | BioProject | BioSample | SRA runs (HPRC) / SMRT cells (1KGP-PacBio) |
|---|---|---|---|---|
| HG04215 | 1KGP-PacBio | – | – | HG04215-W-0 |
| HG03642 | 1KGP-PacBio | – | – | HG03642-W-0 |
| HG03679 | 1KGP-PacBio | – | – | HG03679-W-0 |
| HG02945 | 1KGP-PacBio | – | – | HG02945-C-0; HG02945-W-0 |
| HG00555 | 1KGP-PacBio | – | – | HG00555-W-0 |
| HG00477 | 1KGP-PacBio | – | – | HG00477-C-0; HG00477-W-0 |
| NA20826 | 1KGP-PacBio | – | – | GM20826-W-0 |
| HG03801 | 1KGP-PacBio | – | – | HG03801-C-0; HG03801-W-0 |
| HG01880 | 1KGP-PacBio | – | – | HG01880-C-0; HG01880-W-0 |
| HG01276 | 1KGP-PacBio | – | – | HG01276-W-0 |
| HG00474 | 1KGP-PacBio | – | – | HG00474-W-0 |
| HG01517 | 1KGP-PacBio | – | – | HG01517-W-0 |
| HG02661 | 1KGP-PacBio | – | – | HG02661-W-0 |
| HG03116 | 1KGP-PacBio | – | – | HG03116-C-0; HG03116-W-0 |
| NA19794 | 1KGP-PacBio | – | – | GM19794-W-0 |
| HG02126 | 1KGP-PacBio | – | – | HG02126-W-0 |

| | | | | |
| --- | --- | --- | --- | --- |
| NA20775 | 1KGP-PacBio | – | – | GM20775-W-0 |
| HG02701 | 1KGP-PacBio | – | – | HG02701-W-0 |
| NA19117 | 1KGP-PacBio | – | – | GM19117-W-1 |
| HG01937 | 1KGP-PacBio | – | – | HG01937-W-0 |
| HG00459 | 1KGP-PacBio | – | – | HG00459-W-0 |
| HG00138 | 1KGP-PacBio | – | – | HG00138-W-0 |
| NA21128 | 1KGP-PacBio | – | – | GM21128-W-0 |
| HG01916 | 1KGP-PacBio | – | – | HG01916-W-0 |
| HG01103 | 1KGP-PacBio | – | – | HG01103-W-0 |
| NA19077 | 1KGP-PacBio | – | – | GM19077-W-0 |
| NA20811 | 1KGP-PacBio | – | – | GM20811-W-0 |
| HG02726 | 1KGP-PacBio | – | – | HG02726-W-0 |
| NA19350 | 1KGP-PacBio | – | – | GM19350-W-0 |
| HG01068 | 1KGP-PacBio | – | – | HG01068-W-0 |
| NA19083 | 1KGP-PacBio | – | – | GM19083-W-0 |
| HG00260 | 1KGP-PacBio | – | – | HG00260-W-0 |
| HG03576 | 1KGP-PacBio | – | – | HG03576-W-0 |
| HG01443 | 1KGP-PacBio | – | – | HG01443-W-0 |
| NA19084 | 1KGP-PacBio | – | – | GM19084-W-0 |
| HG00373 | 1KGP-PacBio | – | – | HG00373-W-0 |
| NA19226 | 1KGP-PacBio | – | – | GM19226-W-0 |
| HG01526 | 1KGP-PacBio | – | – | HG01526-C-0; HG01526-W-0 |
| HG02862 | 1KGP-PacBio | – | – | HG02862-W-0 |
| NA20525 | 1KGP-PacBio | – | – | GM20525-W-1 |
| NA20299 | 1KGP-PacBio | – | – | GM20299-W-0 |
| HG01258 | 1KGP-PacBio | – | – | HG01258-W-0 |
| HG01530 | 1KGP-PacBio | – | – | HG01530-W-0 |
| NA20355 | 1KGP-PacBio | – | – | GM20355-W-0 |
| HG01579 | 1KGP-PacBio | – | – | HG01579-C-0; HG01579-W-0 |
| HG01577 | 1KGP-PacBio | – | – | HG01577-W-0 |
| HG01578 | 1KGP-PacBio | – | – | HG01578-C-0 |
| HG01891 | HPRC | PRJNA701308 | SAMN17861236 | SRR29483159; + 4 SMRT cell(s) without a run accession in the HPRC index |
| NA18952 | HPRC | PRJNA701308 | SAMN41021621 | SRR29396857, SRR29396858 |
| HG00321 | HPRC | PRJNA701308 | SAMN41021636 | SRR29396916, SRR29396917, SRR29396918, SRR29396919 |
| HG02602 | HPRC | PRJNA701308 | SAMN26237507 | SRR25618926, SRR30545907, SRR30545908, SRR30545910 |
| HG01123 | HPRC | PRJNA701308 | SAMN17861232 | SRR29483114, SRR29483115; + 4 SMRT cell(s) without a run accession in the HPRC index |

| | | | | |
|---|---|---|---|---|
| HG02486 | HPRC | PRJNA701308 | SAMN17861238 | SRR29483248, SRR29483249; + 6 SMRT cell(s) without a run accession in the HPRC index |
| HG00597 | HPRC | PRJNA701308 | SAMN33621944 | SRR26545305; + 2 SMRT cell(s) without a run accession in the HPRC index |
| HG00232 | HPRC | PRJNA701308 | SAMN41021635 | SRR29396836, SRR29396847, SRR29396866, SRR29396922, SRR29396923, SRR29396924 |
| HG04157 | HPRC | PRJNA701308 | SAMN37706909 | SRR30151642, SRR30151643, SRR30151644, SRR30151645, SRR30338072 |
| HG01074 | HPRC | PRJNA701308 | SAMN33758782 | SRR26545303, SRR29483147, SRR29483186 |
| HG06807 | HPRC | PRJNA701308 | SAMN33621959 | SRR26545317; + 2 SMRT cell(s) without a run accession in the HPRC index |
| HG02523 | HPRC | PRJNA701308 | SAMN26237506 | SRR25618927, SRR30545913, SRR30545914, SRR30545915, SRR30545916 |
| HG00350 | HPRC | PRJNA701308 | SAMN41021654 | SRR29483126, SRR29483185, SRR29483197 |
| HG04199 | HPRC | PRJNA701308 | SAMN26267389 | SRR25618911, SRR29483253 |
| HG01361 | HPRC | PRJNA701308 | SAMN17861235 | SRR29483098, SRR29483175, SRR30729172, SRR30729173; + 5 SMRT cell(s) without a run accession in the HPRC index |
| HG03516 | HPRC | PRJNA701308 | SAMN17861241 | SRR29483076, SRR30729149, SRR30729150; + 4 SMRT cell(s) without a run accession in the HPRC index |
| HG00706 | HPRC | PRJNA701308 | SAMN37706905 | SRR30151636, SRR30151641, SRR30151652, SRR30151653, SRR30338074 |
| HG00253 | HPRC | PRJNA701308 | SAMN41021666 | SRR29405807, SRR29405815 |
| HG03804 | HPRC | PRJNA701308 | SAMN37706907 | SRR30151630, SRR30151631, SRR30151650, SRR30151651, SRR30338068 |
| HG01993 | HPRC | PRJNA701308 | SAMN26237501 | SRR25618937, |

| | | | | |
| --- | --- | --- | --- | --- |
| | | | | SRR30545920, SRR30545931, SRR30545942 |
| NA19036 | HPRC | PRJNA701308 | SAMN41021642 | SRR29405780, SRR29405781 |
| NA19240 | HPRC | PRJNA731524 | SAMN03838746 | 3 SMRT cells without a run accession in the HPRC index |

1KGP-PacBio SMRT cells are at s3://1000g-ont/1KGP_PacBio_WGS/Raw_Data/<cell>/<cell>.hifi_reads.bam (1000 Genomes Long-Read Sequencing Consortium, AWS Open Data; NA samples are named GM there). HPRC runs are from the HPRC raw-data index (BioProject PRJNA701308 unless stated).

### References


**Articles**

1000 Genomes Project Consortium. 2015. A global reference for human genetic variation. Nature 526: 68–74. doi:10.1038/nature15393

Abi-Rached L, Gouret P, Yeh J-H, Di Cristofaro J, Pontarotti P, Picard C, Paganini J. 2018. Immune diversity sheds light on missing variation in worldwide genetic diversity panels. PLoS One 13: e0206512. doi:10.1371/journal.pone.0206512

Barker DJ, Maccari G, Georgiou X, Cooper MA, Flicek P, Robinson J, Marsh SGE. 2023. The IPD-IMGT/HLA Database. Nucleic Acids Res 51: D1053–D1060. doi:10.1093/nar/gkac1011

Bushnell B. 2014. BBMap: a fast, accurate, splice-aware aligner. Lawrence Berkeley National Laboratory. https://sourceforge.net/projects/bbmap/

Byrska-Bishop M, Evani US, Zhao X, et al. 2022. High-coverage whole-genome sequencing of the expanded 1000 Genomes Project cohort including 602 trios. Cell 185: 3426–3440.e19. doi:10.1016/j.cell.2022.08.004

Camacho C, Coulouris G, Avagyan V, Ma N, Papadopoulos J, Bealer K, Madden TL. 2009. BLAST+: architecture and applications. BMC Bioinformatics 10: 421. doi:10.1186/1471-2105-10-421

Cheng H, Concepcion GT, Feng X, Zhang H, Li H. 2021. Haplotype-resolved de novo assembly using phased assembly graphs with hifiasm. Nat Methods 18: 170–175. doi:10.1038/s41592-020-01056-5

Danecek P, Bonfield JK, Liddle J, et al. 2021. Twelve years of SAMtools and BCFtools. GigaScience 10: giab008. doi:10.1093/gigascience/giab008

Excoffier L, Slatkin M. 1995. Maximum-likelihood estimation of molecular haplotype frequencies in a diploid population. Mol Biol Evol 12: 921–927. doi:10.1093/oxfordjournals.molbev.a040269

Lees WD, Saha S, Yaari G, Watson CT. 2024. Digger: directed annotation of immunoglobulin and T cell receptor V, D, and J gene sequences and assemblies. Bioinformatics 40: btae144. doi:10.1093/bioinformatics/btae144

Lefranc M-P, Giudicelli V, Duroux P, et al. 2015. IMGT®, the international ImMunoGeneTics information system® 25 years on. Nucleic Acids Res 43: D413–D422. doi:10.1093/nar/gku1056

Li H. 2018. Minimap2: pairwise alignment for nucleotide sequences. Bioinformatics 34: 3094–3100. doi:10.1093/bioinformatics/bty191

Li H. 2023. Protein-to-genome alignment with miniprot. Bioinformatics 39: btad014. doi:10.1093/bioinformatics/btad014

Li N, Stephens M. 2003. Modeling linkage disequilibrium and identifying recombination hotspots using single-nucleotide polymorphism data. Genetics 165: 2213–2233. doi:10.1093/genetics/165.4.2213

Logsdon GA, Ebert P, Audano PA, et al. 2025. Complex genetic variation in nearly complete human genomes. Nature 644: 430–441. doi:10.1038/s41586-025-09140-6

Lucas JK, et al. 2026. HPRC2: a human pangenome reference with near-complete coverage of common genetic variation. bioRxiv. doi:10.64898/2026.07.21.739710

Morgulis A, Gertz EM, Schäffer AA, Agarwala R. 2006. A fast and symmetric DUST implementation to mask low-complexity DNA sequences. J Comput Biol 13: 1028–1040. doi:10.1089/cmb.2006.13.1028

Nagelkerke SQ, Schmidt DE, de Haas M, Kuijpers TW. 2019. Genetic variation in low-to-medium-affinity Fcγ receptors: functional consequences, disease associations, and opportunities for personalized medicine. Front Immunol 10: 2237. doi:10.3389/fimmu.2019.02237

Nurk S, Koren S, Rhie A, et al. 2022. The complete sequence of a human genome. Science 376: 44–53. doi:10.1126/science.abj6987

Robinson J, Halliwell JA, McWilliam H, Lopez R, Marsh SGE. 2013. IPD—the Immuno-Polymorphism Database. Nucleic Acids Res 41: D1234–D1240. doi:10.1093/nar/gks1140

Schneider VA, Graves-Lindsay T, Howe K, et al. 2017. Evaluation of GRCh38 and de novo haploid genome assemblies demonstrates the enduring quality of the reference assembly. Genome Res 27: 849–864. doi:10.1101/gr.213611.116

UniProt Consortium. 2023. UniProt: the Universal Protein Knowledgebase in 2023. Nucleic Acids Res 51: D523–D531. doi:10.1093/nar/gkac1052

Wilson EB. 1927. Probable inference, the law of succession, and statistical inference. J Am Stat Assoc 22: 209–212. doi:10.1080/01621459.1927.10502953

Zhou Y, Song L, Li H. 2024. Full-resolution HLA and KIR gene annotations for human genome assemblies. Genome Res 34: 1931–1941. doi:10.1101/gr.278985.124


#### Software

- BBTools (BBDuk) 39.81 — https://sourceforge.net/projects/bbmap/
- BLAST+ 2.16.0 / 2.17.0 — https://blast.ncbi.nlm.nih.gov/
- Digger (receptor-digger) 0.9.0 — https://github.com/williamdlees/digger; receptor-utils 0.0.69 — https://github.com/williamdlees/receptor_utils
- hifiasm 0.25.0-r726 — https://github.com/chhylp123/hifiasm
- Immuannot, commit 31362c370123f6706a04ffdda6a3bf0c108328e0 (2025-03-13) — https://github.com/YingZhou001/Immuannot
- minimap2 2.30-r1287 and 2.28-r1209 — https://github.com/lh3/minimap2
- miniprot 0.18-r281 — https://github.com/lh3/miniprot
- pyahocorasick 2.3.1 — https://github.com/WojciechMula/pyahocorasick
- pysam 0.23.3 — https://github.com/pysam-developers/pysam

• samtools 1.23.1 / 1.25 — https://www.htslib.org/

• Workflow code (this study) — to be released on GitHub and archived at Zenodo; URL, version tag and DOI added on release

**Databases and data resources**

• GRCh38.p14 (GCF_000001405.40), NCBI RefSeq; UCSC hg38 soft-masked sequence — Schneider et al. 2017

• T2T-CHM13 v2.0 — Nurk et al. 2022

• IPD-IMGT/HLA release 3.59.0 — https://www.ebi.ac.uk/ipd/imgt/hla/ (Barker et al. 2023)

• IPD-KIR release 2.13.0 — https://www.ebi.ac.uk/ipd/kir/ (Robinson et al. 2013)

• IMGT reference directory (IG/TR germline sets via receptor-utils) — https://www.imgt.org/ (Lefranc et al. 2015)

• UniProt precursor sequences P12318, P31994, P31995, P08637, O75015 — https://www.uniprot.org/ (UniProt Consortium 2023)

• HPRC release 2 assemblies (assemblies_release2_v1.0 index) and PacBio HiFi reads, BioProject PRJNA701308 (and PRJNA731524) — https://humanpangenome.org/hprc-data-release-2 (Lucas et al. 2026)

• HGSVC3 Verkko assemblies — Logsdon et al. 2025

• 1000 Genomes Long-Read Sequencing Consortium PacBio Revio HiFi reads — s3://1000g-ont/1KGP_PacBio_WGS/ (AWS Open Data)

• 1000 Genomes pedigree and sample information — 1000 Genomes Project Consortium 2015; Byrska-Bishop et al. 2022

• 1000 Genomes HLA types (1000G-HLA-update-v3) — Abi-Rached et al. 2018

• Zhou Y, Li H. 2025. HLA and KIR allele genotyping for HPRC-frz2 haplotype assemblies (v3). Zenodo. doi:10.5281/zenodo.15285071
